# Partitioning of ATR activation platforms governs ATR inhibitor response

**DOI:** 10.64898/2026.12.14.773102

**Authors:** Shrabasti Roychoudhury, George Lantz, Daniela D. Villalobos, Tahireh Markert, Aleem Syed, Raviprasad Kuthethur, Ke Cong, Gabriela Gonzalez-Vasquez, Vaishnavi Anand, Parth Choudhari, Aniruddha Sarkar, Huy Nguyen, Sharmistha Pal, Daphne Haas-Kogan, AJ Jens, Elena Ivanova, Ursula A. Matulonis, Joyce F. Liu, Panagiotis A. Konstantinopoulos, Arnab Ray Chaudhuri, David Cortez, Dipanjan Chowdhury

**Author notes:** First Authors (Shrabasti Roychoudhury, George Lantz).

## Abstract

ATR safeguards genome integrity during replication, a vulnerability exploited by cancer yet inconsistently targeted by ATR inhibitors (ATRi). Two allosteric activators, ETAA1 and TOPBP1, engage ATR on distinct DNA platforms. Through genome-scale CRISPR loss-of-function screening and orthogonal validation in cell, patient-derived organoid and xenograft models, we identify ETAA1 as a determinant of ATRi response. ETAA1 deficiency rewires ATR signaling toward the TOPBP1–9-1-1 pathway, sustaining ATR-CHK1 activity despite ATRi exposure, independently of ATM and DNA-PK but requiring RAD9-dependent TOPBP1 recruitment. AlphaFold3 modeling predicts an ETAA1-specific interface in the ATR HEAT-repeat domain, enabling a mutant that selectively uncouples ETAA1-dependent activation. Electron microscopy shows that ETAA1 loss promotes fork reversal while limiting ATRi-induced PRIMPOL-mediated ssDNA gaps. ATRi suppresses signaling from chromatin-bound ETAA1–ATR complexes and reduces ETAA1 expression, converging on TOPBP1-dependent activation. These findings establish that TOPBP1-dependent signaling is relatively preserved upon ATRi treatment or ETAA1 loss, fundamentally changing therapeutic strategy.

## Introduction

Replication stress (RS) is a hallmark of cancer and a clinically exploitable vulnerability. It arises from intrinsic cellular processes, oncogenic alterations, or exogenous genotoxic insults, all of which perturb DNA replication dynamics and compromise genome integrity^1^. The serine/threonine kinase ATR (ataxia telangiectasia and Rad3-related protein) is a central regulator of the RS response, coordinating both unperturbed DNA replication and adaptive responses to exogenous stress^2^. Upon activation, ATR coordinates multiple protective functions, including: (i) regulating replication-fork fate by selecting appropriate resolution and recovery pathways; (ii) suppressing dormant origin firing to prevent unscheduled replication initiation; (iii) enforcing S/G2-phase cell-cycle arrest to avoid transmission of DNA damage into mitosis; and (iv) stimulating DNA repair pathways-such as homologous recombination (HR), the Fanconi anemia (FA) pathway, interstrand crosslink (ICL) repair, and post replicative repair pathways (PRR) to maintain genome integrity^2^. Emerging evidence demonstrates that many cancers co-opt ATR-mediated signaling to sustain rapid proliferation under heightened RS conditions. This dependency has catalyzed intense efforts to develop and characterize ATR inhibitors, several of which are now in clinical trials across a range of malignancies for their single-agent activity, in rationally selected combinations, and for their capacity to overcome therapeutic resistance or promote anti-tumour immunity^3^. Given its essential role in development and genome maintenance^4,5^, ATRi was initially expected to be broadly cytotoxic. However, clinical responses to ATR inhibitors have proven heterogeneous, and robust predictive biomarkers remain lacking. This disconnect between the essential, non-redundant requirement for ATR in normal development and the selective therapeutic window for ATRi in cancer highlights a fundamental gap in understanding how ATR signaling is differentially regulated across tumor contexts.

Unlike other PIKKs (Phosphatidylinositol 3-Kinase–Related Kinases), ATR possesses a uniquely broad capacity to sense and respond to diverse forms of genotoxic stress, making it a versatile genome surveillance kinase and an attractive therapeutic target. ATR, together with its obligate partner ATRIP^6^, is recruited and activated on single-stranded DNA (ssDNA) coated by replication protein A (RPA) at stalled replication forks^7-9^, resected double-strand break (DSB) ends^10^, and a wide spectrum of atypical DNA structures^11^ including gapped duplex DNA, transcription- or mitosis-associated R-loops^12,13^, and the non-homologous segments of the X and Y chromosomes during meiosis^14^. Under physiological conditions, ATR activation is driven by two structurally and mechanistically distinct activators, ETAA1 and TOPBP1, which engage ATR through related activation domains but respond to distinct DNA contexts. ETAA1 is directly recruited through RPA-ssDNA binding^15-17^, enabling rapid activation at stalled forks or sites of ssDNA accumulation, whereas TOPBP1 is targeted to 5′ ssDNA-dsDNA junctions via the RAD9-RAD1-HUS1 (9-1-1) clamp^18-20^, positioning it as the predominant activator under conditions of severe or persistent replication stress. Consistent with these recruitment mechanisms, genetic studies reveal distinct ATR-dependent phosphorylation programs arising from ETAA1 versus TOPBP1 loss^21,22^. ETAA1’s ability to sense ssDNA directly makes it the principal activator of ATR during both normal and stress-induced replication^2,23^, while TOPBP1’s dependence on structured 5′ junctions restrict its dominance to high-stress contexts. Together, these differences give rise to functionally distinct ATR signaling outputs, establishing a context-dependent and multilayered checkpoint response with significant therapeutic implications.

Until recently, high-resolution structural information on the human ATR-ATRIP complex was lacking, with existing models largely inferred from the related kinase, DNA-PK. Recent cryo-EM structures of the human ATR–ATRIP complex with ATRi have revealed a conformationally constrained dimer of heterodimers, with the kinase domain poised for allosteric regulation^24^. These findings raise important questions about how ETAA1 and TOPBP1, each with unique domain organizations, interaction surfaces, and biological roles, access and remodel the ATR regulatory landscape to achieve activation. Notably, newly resolved structures of the ATR activation domains (AADs) of ATR–ATRIP bound to ETAA1 or TOPBP1 demonstrate that the two activators engage distinct interfaces and induce different conformational rearrangements within the complex ^25^. However, how ATR inhibitors, which occupy the ATP-binding pocket and constrain ATR conformation, differentially affect activator engagement and allosteric transitions is not understood. Deciphering how ETAA1- versus TOPBP1-mediated activation is differentially affected by ATR conformation, inhibitor engagement, and replication stress context is essential for decoding ATR signaling logic and for optimizing ATR-targeted therapeutic strategies.

Here, we demonstrate that ATRi response is fundamentally shaped by the partitioning of ATR between ETAA1- and TOPBP1-driven activation complexes. Through an unbiased genome-scale CRISPR screen and extensive orthogonal validation, we identify ETAA1 loss as a robust determinant of ATRi resistance. Unexpectedly, both ETAA1 deficiency and acute ATRi treatment converge on a TOPBP1-dependent paradoxical ATR-CHK1 signaling state, revealing that the two activation platforms are not equally susceptible to ATR inhibition in cells. Our findings support a model in which a shift in the balance of ATR activation platforms under pharmacological pressure sustains residual kinase output and limits therapeutic efficacy, with direct implications for biomarker development and rational combination strategies.

## Results

### Loss-of-function genetic screen identifies ETAA1 as a top determinant of ATR inhibitor response

To identify genetic determinants of ATR inhibitor response in cancers with high replication stress, we performed a genome-scale CRISPR knockout screen using the Brunello library in two TP53-mutant high-grade serous ovarian carcinoma (HGSOC) lines, OVCAR8 and TYKNU, with an ATR inhibitor (ATRi; BAY1895344/elimusertib) (**Fig.1a, Supplementary Fig.1a,b)**. A gene-centric comparison of mean log_2_ fold changes (LFC) across the two cell lines identified common factors associated with ATRi sensitivity and resistance **(Fig.1b,Sup Table 1)**. ETAA1 emerged as one of the strongest common resistance-enriched hits in these two cell lines **(Fig.1b).** Transient siRNA-mediated ETAA1 depletion in both lines recapitulated this resistance against multiple structurally distinct ATR inhibitors (elimusertib-BAY1895344, alnodesertib-ART0380, berzosertib-VE-822) **(Fig.1c,Supplementary Fig.1c)**. To establish causality in an isogenic, non-transformed background, we generated ETAA1 knockout clones in RPE1 TP53^−/−^ background **(Fig.1d)**. ETAA1 knockout recapitulated ATRi (**BAY1895344, ART0380, and tuvusertib**) resistance in both short-term viability assays and clonogenic survival assay **(Fig.1d,e)**. Notably, ETAA1 loss did not confer broad tolerance to replication stress: ETAA1-deficient cells remained sensitive to classical replication stressors such as hydroxyurea and etoposide (**Supplementary Fig.1d**), indicating that the phenotype is selective for ATRi response rather than a general replication-stress resistance state. Importantly, ETAA1 re-expression restored ATRi sensitivity, supporting that cellular ETAA1 abundance is a key determinant of inhibitor response **(Fig.1f)**. To determine whether ETAA1’s ATR-activating function specifically drives the ATRi resistance, we turned to a previously characterized HCT116 cells expressing an ETAA1 separation-of-function mutant lacking the ATR activation domain (ETAA1-ΔAAD)^21^ (**Fig.1g**). These ETAA1-ΔAAD cells express a mutant ETAA1 protein that retains the ability to bind RPA and localize to sites of DNA damage, but is unable to bind or activate ATR^21^. Notably, ETAA1-ΔAAD cells phenocopy ETAA1 loss, exhibiting robust ATRi resistance **(Fig.1h,i, Supplementary Fig.1e)**. Together, these data establish that the ETAA1–ATR association is critical for ATRi response.

**Figure 1.**
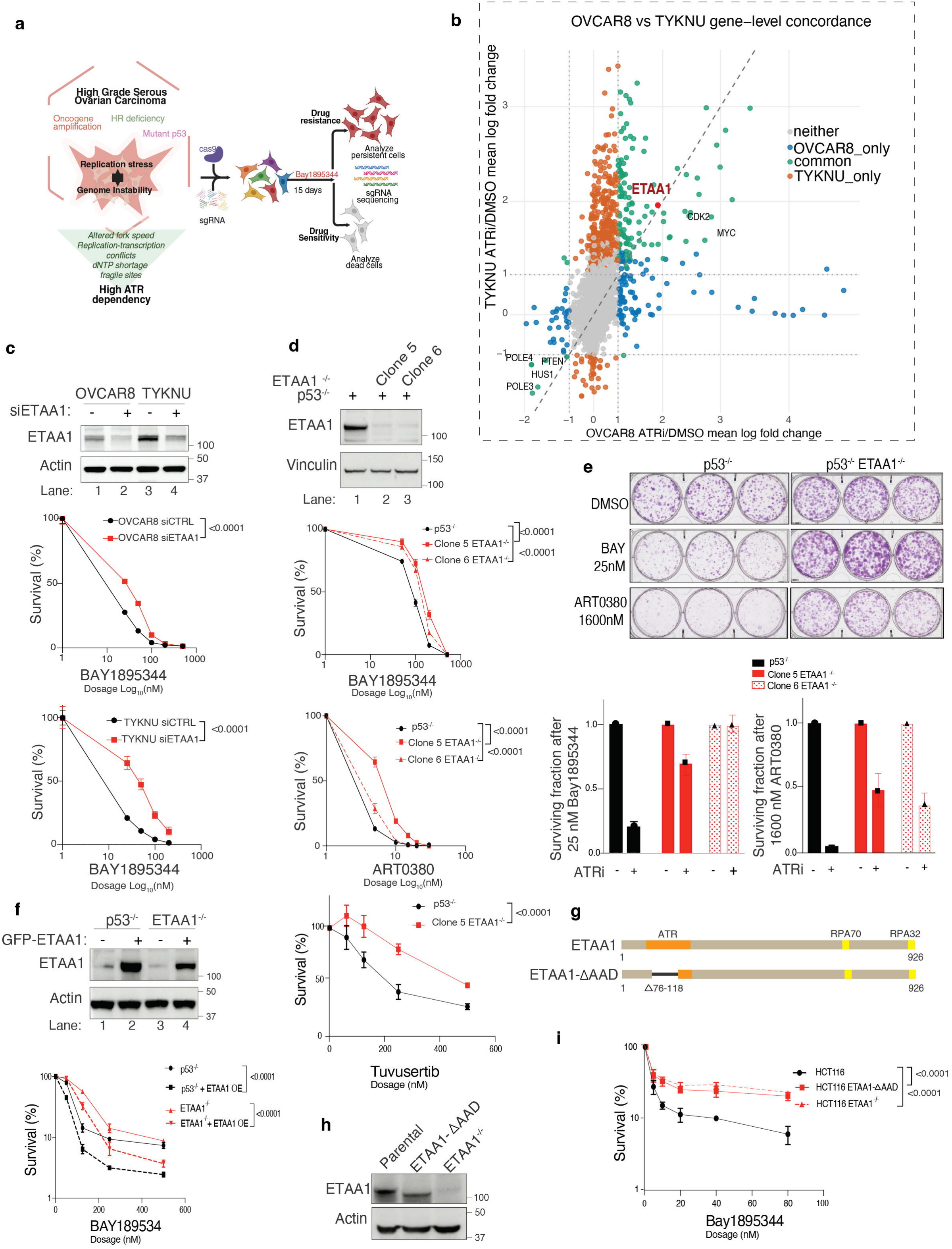
Loss-of-function genetic screen identifies ETAA1 as a key determinant of ATR inhibitor sensitivity. a, Schematic representation of the CRISPR–Cas9 loss-of-function screen used to identify genes modulating cellular response to ATR inhibition. b, Gene-centric comparison of average log fold change (LFC) following ATR inhibitor (ATRi; BAY1895344) treatment versus DMSO in TYKNU and OVCAR8 cells. Genes significantly enriched in both cell lines are highlighted in green; ETAA1 is labeled among top shared hits. c, Immunoblot analysis following 48 h siRNA treatment (siETAA1) in OVCAR8 and TYKNU cells. Bottom, dose–response viability curves of cells transfected with siControl or siETAA1 and treated with increasing concentrations of BAY1895344. Data represent mean ± s.d. of n = 5 replicates. d, Immunoblot analysis of ETAA1 protein levels in RPE1 p53 -/- parental cells and ETAA1 -/- knockout clones (Clone 5 and Clone 6). Dose–response curves following treatment with BAY1895344 (top) or ART0380 (middle) or tuvusertib (bottom). Data represent mean ± s.d of n=5 replicates. e, Representative clonogenic assay images of RPE1 p53 -/- parental and ETAA1-/- Clone 6 cells treated with DMSO (control), 25 nM BAY-1895344, or 1600 nM ART0380. Quantification of surviving fraction for ETAA1-/- Clone 5 and Clone 6. Data represent mean ± s.e. of n = 3 biologically independent experiments. f, Immunoblot analysis of GFP-ETAA1 expression in RPE1 p53 -/- and ETAA1-/- Clone 6 cells. Dose–response curves following BAY-1895344 treatment in cells overexpressing GFP-ETAA1. Data represent mean ± s.d of n = 5 replicates. g, Schematic depicting the domain architecture of full-length ETAA1 and the ATR activation domain deletion mutant (ETAA1ΔAAD), indicating the ATR activation domain (AAD), RPA70-binding domain, and RPA32-binding domain.h, Immunoblot analysis of ETAA1 protein levels in HCT116 parental, ETAA1 ATR activation domain deletion mutant (ETAA1ΔAAD; Δ76–118), and ETAA1 knockout cells. i, Dose–response curves of HCT116 parental, ETAA1ΔAAD, and ETAA1 ^-/-^ cells treated with BAY-1895344. Data represent mean ± s.d. of n = 5 replicates. Statistical analysis: Dose–response curves were fitted using nonlinear regression. Statistical significance between conditions was assessed using two-tailed unpaired Student’s t-tests unless otherwise stated.

### ETAA1 loss or ATRi treatment paradoxically sustains ATR-dependent CHK1 phosphorylation

Because ETAA1 is an allosteric activator of ATR, we initially expected its loss to reduce ATR signaling and phenocopy ATR inhibition similar to depletion of the 9-1-1 complex components HUS1, RAD9, and RAD1 (**Fig. 1b**). The observed ATRi resistance was unexpected. To assess the fidelity of ATR inhibition, we therefore examined ATRi-dependent suppression of canonical ATR phosphorylation targets - including CHK1 (Ser317 and Ser345), pATR (Thr1989), and RPA2 (Ser33 and Ser4/Ser8), among others. Upon hydroxyurea (HU) treatment, loss of ETAA1 resulted in more robust pCHK1 activation than in control cells at both low (0.5 mM) and high (2 mM) HU doses (**Fig.2a)**. Surprisingly, even under acute ATR inhibitor exposure (500 nM for 3 hours), ETAA1-deficient cells paradoxically maintained increased pCHK1 signaling relative to controls **(Fig.2a)**. Of note, this acute ATRi treatment condition did not markedly perturb cell-cycle distribution (**Supplementary Fig.2a**). Notably, ATR autophosphorylation at Thr1989, as well as ATR-dependent phosphorylation of RPA2 at S33, were very sensitive to ETAA1 status, whereas total ATR and TOPBP1 protein levels remained unchanged. Of note, ATR autophosphorylation at Thr1989 was not sensitive to acute ATRi treatment **(Fig.2a,b).** As an internal control for DNA damage, pKAP1 was detectable only at high-dose HU, or longer ATRi treatment and induced more upon ETAA1 loss, consistent with its role as a damage-induced phosphorylation marker (**Fig.2a,b**). Time-course and dose analyses demonstrated that this pCHK1 signal was sustained and increased over time in ETAA1-deleted lines during ATR inhibitor exposure (**Fig.2b, Supplementary Fig.2b**).To determine whether the elevated pCHK1 signal reflected bona fide ATR activity rather than compensation by an alternative kinase, we directly depleted ATR. Knockdown of ATR in ETAA1⁻/⁻ cells abolished the heightened pCHK1 signal, demonstrating that the persistence of pCHK1 is strictly ATR-dependent, even in the presence of ATR inhibitor treatment (**Fig.2c**).

**Figure 2.**
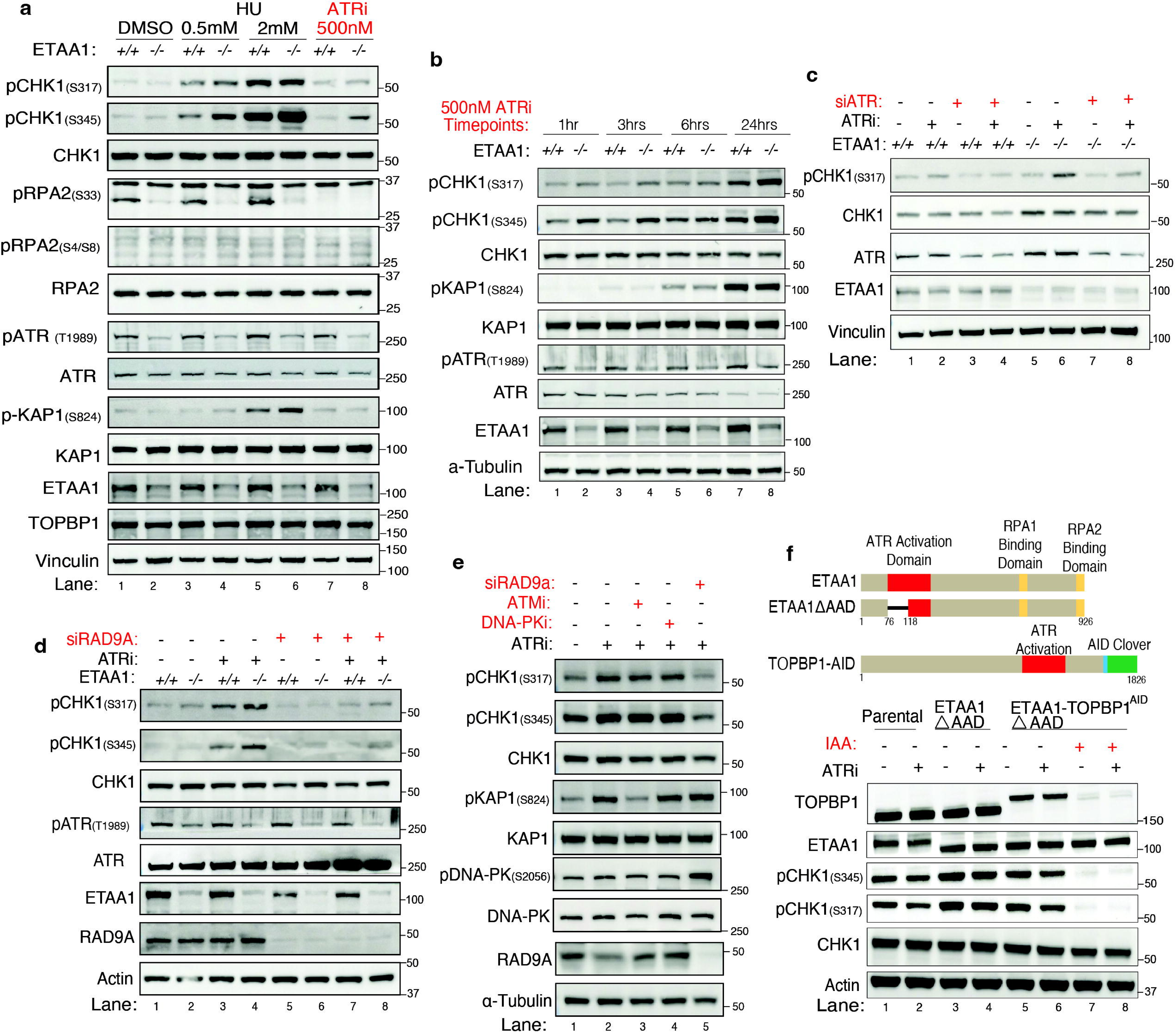
ETAA1 loss sustains ATR-dependent CHK1 phosphorylation during ATR inhibition. a, Immunoblot analysis of replication stress signaling markers in RPE1 p53 -/- parental and ETAA1 -/- cells treated with vehicle, hydroxyurea (0.5 mM or 2 mM), or ATR inhibitor (ATRi; BAY-1895344, 500 nM) for 3 h. b, Time-course immunoblot analysis of CHK1 phosphorylation in RPE1 p53 -/- and ETAA1 -/- cells treated with ATRi (BAY-1895344, 500 nM) for the indicated times (1, 3, 6, and 24 h). c, Immunoblot analysis of RPE1 p53 -/- and ETAA1 -/- cells transfected with siControl or siATR, followed by treatment with ATRi (500 nM) for 3 h. d, Immunoblot analysis of RPE1 p53 -/- and ETAA1 -/- cells transfected with siControl or siRAD9, followed by treatment with ATRi (500 nM) for 3 h. e, Immunoblot analysis of RPE1 p53 -/- ETAA1 -/- cells treated with ATRi (500 nM, 3 h) alone or in combination with ATM inhibitor (ATMi; 500 nM 3 h), DNA-PK inhibitor (DNA-PKi; 500 nM 3h), or siRAD9A (48 h), probing the contribution of parallel checkpoint pathways to CHK1 phosphorylation. f, Domain schematics of full-length ETAA1, the ATR activation domain deletion mutant (ETAA1ΔAAD), and the TOPBP1-AID construct. Immunoblot analysis of HCT116 parental, ETAA1ΔAAD, and HCT116 ETAA1ΔAAD TOPBP1-AID cells treated with ATRi (500 nM, 3 h) and/or auxin (IAA; dose and duration as indicated) to induce TOPBP1 degradation. All immunoblot experiments shown are representative of n = 2–3 biologically independent experiments with similar results.

We next evaluated which ATR activation platform drives the sustained CHK1 signaling. Unlike ETAA1, TOPBP1 has multiple ATR-independent cellular functions including a critical role in replication initiation ^26^. Thus, genetic disruption of TOPBP1 can impair origin firing, complicating the interpretation of its contribution to CHK1 phosphorylation and can also be highly toxic, we instead disrupted the 9-1-1 complex–dependent arm of TOPBP1-mediated ATR activation by depleting RAD9 (**Fig.2d**). RAD9 depletion eliminated the sustained pCHK1 signal in ETAA1-deficient cells treated with ATR inhibitor, indicating that sustained ATR signaling depends on the TOPBP1/9-1-1 axis (**Fig.2d**). Notably, co-treatment with ATM or DNA-PK inhibitors, or siRNA-mediated depletion of either kinase, did not suppress the persistent pCHK1 signal in ETAA1^-/-^ cells (**Fig.2e, Supplementary Fig.2c**). In contrast, disruption of the RAD9-mediated TOPBP1–ATR activation pathway effectively abolished the signal, confirming that the sustained pCHK1 signal does not arise from compensatory activity of other PI3K-related kinases (**Fig.2e**). This finding is consistent with prior work showing that an ATM chimeric protein containing an ATRIP-binding site failed to phosphorylate CHK1 in ATR^flox/−^ cells and support viability upon endogenous ATR deletion^27^.

Moreover, when comparing HCT116 parental and ETAA1-ΔAAD cells, we observed elevated pCHK1 in the presence of ATRi; however, this signal was completely abolished in ETAA1-ΔAAD/TOPBP1-AID cells (conditionally deficient for both ATR-activating pathways) when TOPBP1 was acutely degraded (**Fig.2f**). Together, these results indicate that ATR inhibitor-treated cells can maintain CHK1 phosphorylation through a TOPBP1–9-1-1–dependent ATR activation route.

### ATR inhibition and ETAA1 loss increase ATR–RAD9-TOPBP1 association

The persistence of TOPBP1-dependent pCHK1 signaling under ATR inhibition suggested that ATRi treatment shifts ATR complex composition. Consistent with this, proximity ligation assays revealed increased ATR–TOPBP1 interaction—comparable to that induced by HU—both in acute ATRi-treated cells and in ETAA1^-/-^cells (**Fig.3a, Supplementary Fig.3a**), suggesting that both ETAA1 loss and acute ATR inhibition promote a shift in the balance of ATR activation toward TOPBP1-associated complexes. Importantly, the ATR–TOPBP1 interaction did not change upon CHK1 inhibitor treatment (MK-8776) (**Supplementary Fig.3b**), indicating that this interaction reflects a signaling-specific, ATR-directed assembly rather than a secondary consequence of altered CHK1 activity.

**Figure 3.**
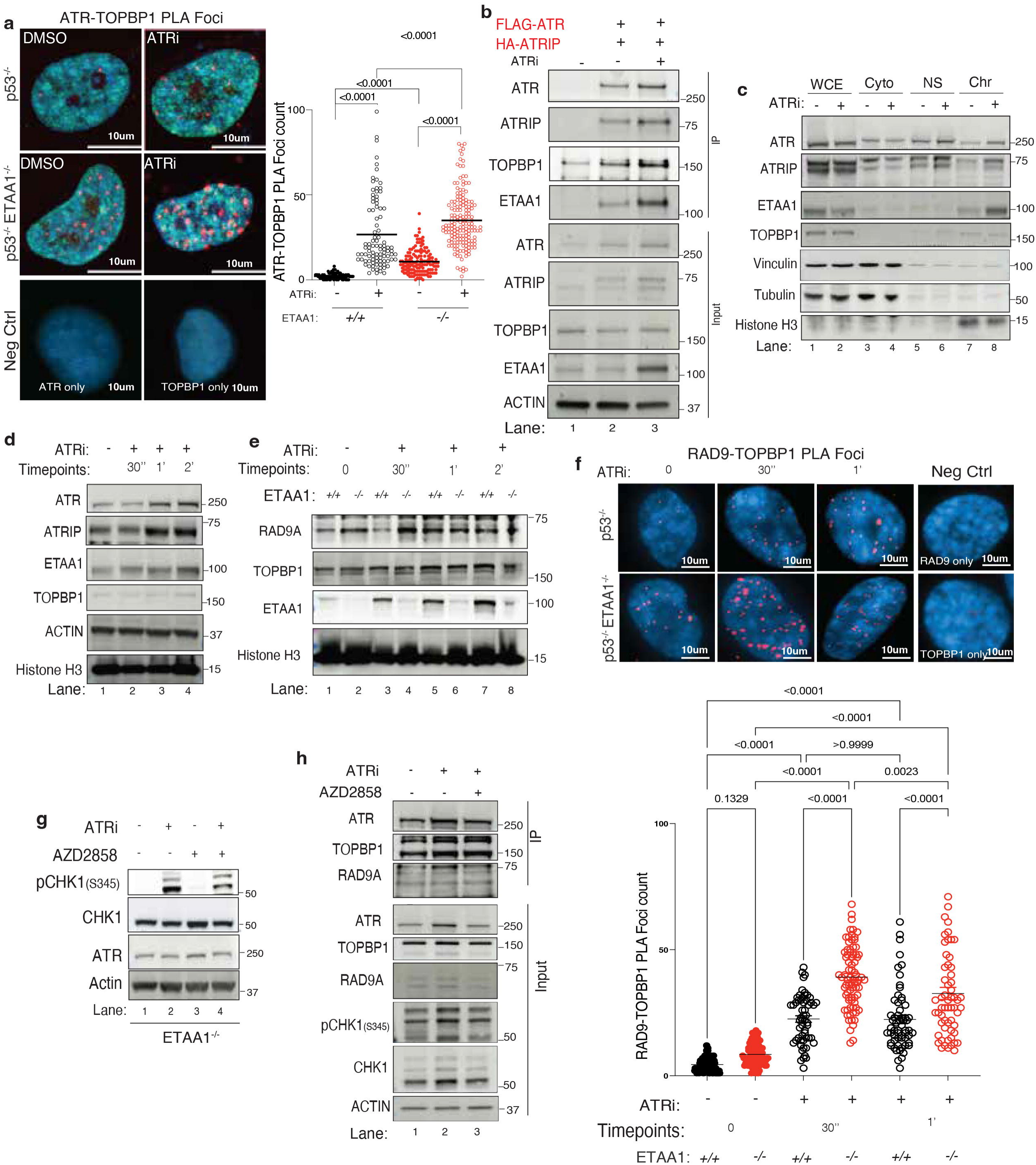
ATR inhibition and ETAA1 loss increase ATR–RAD9-TOPBP1 association. a, Representative immunofluorescence images of ATR–TOPBP1 proximity ligation assay foci in RPE1 p53 -/- and ETAA1 -/- cells treated with vehicle or ATR inhibitor (BAY1895344, 500 nM) for 3 h. Scale bar, 10 μm. Right, quantification of ATR–TOPBP1 PLA foci per EdU -/- cell under the indicated conditions. Data represent mean ± s.e from n = 3 biologically independent experiments; statistical significance was assessed using two-tailed unpaired Student’s t-tests.b, FLAG-ATR was immunoprecipitated from chromatin fractions of HEK293T cells expressing FLAG-ATR and HA-ATRIP following treatment with vehicle or the ATR inhibitor BAY1895344 (500 nM, 3 h). Immunoprecipitated ATR–ATRIP complexes were analyzed by immunoblotting with the indicated antibodies. c, Immunoblot analysis of whole-cell extract, cytoplasmic, nuclear-soluble, and chromatin-bound fractions from HEK293T cells overexpressing FLAG-ATR and HA-ATRIP, treated with or without ATRi (500 nM, 3 h). d, Time-course immunoblot analysis of chromatin fractions from HEK293T cells treated with ATRi (BAY1895344, 500 nM). e, Time-course immunoblot analysis of chromatin fractions from HEK293T parental and ETAA1-/- knockout cells treated with ATRi (BAY1895344, 500 nM). f, (Top) Representative immunofluorescence images of RAD9–TOPBP1 proximity ligation assay foci in RPE1 p53-/- and ETAA1-/- cells treated with vehicle or ATR inhibitor (BAY1895344, 500 nM) for 3 h. Scale bar, 10 μm.Bottom, quantification of RAD9–TOPBP1 PLA foci per cell under the indicated conditions. Data represent mean ± s.e from n = 3 biologically independent experiments; statistical significance was assessed using two-tailed unpaired Student’s t-tests g, Immunoblot analysis from ETAA1-/- cells treated with ATRi (500 nM, 3 h) alone or in combination with AZD2858 (100nM, 3h).h, FLAG-ATR was immunoprecipitated from chromatin fractions of HEK293T cells expressing FLAG-ATR and HA-ATRIP following treatment with vehicle, the ATR inhibitor BAY1895344 (500 nM, 3 h) alone or in combination with AZD2858 (100nM, 3h). Immunoprecipitated ATR–ATRIP complexes were analyzed by immunoblotting with the indicated antibodies.

Biochemical pulldown of ATR-ATRIP complexes from the chromatin fraction further revealed enhanced association of both TOPBP1 and ETAA1 upon ATRi treatment (**Fig.3b**). Reciprocal immunoprecipitation using ETAA1 confirmed the increased chromatin association of ETAA1-bound ATR complexes following ATRi exposure along with RPA (**Supplementary Fig.3c**). To further characterize how ATRi affects ATR complex composition on DNA, we performed subcellular fractionation. ATRi treatment selectively increased chromatin enrichment of ETAA1 and the ATR–ATRIP complex, while chromatin-bound TOPBP1 levels were unchanged (**Fig.3c**). Consistently, time-course analysis revealed co-enrichment of the ATR–ATRIP–ETAA1 complex at chromatin following ATRi treatment, while TOPBP1 chromatin occupancy was largely unaffected (**Fig.3d**). To understand the shift in ATR activation platform in cells, we compared RAD9 chromatin enrichment in wild-type versus ETAA1^-/-^cells. Time-course analysis revealed relatively high RAD9 in ETAA1^-/-^cells at basal level compared with wild-type cells, increasing further in both upon ATRi treatment (**Fig. 3e**). Moreover, proximity ligation assays revealed increased RAD9–TOPBP1 interaction in ETAA1^-/-^cells upon ATRi treatment (**Fig. 3f**). Together, these data suggest that upon ATRi treatment, ETAA1-ATR-ATRIP remains on RPA-coated ssDNA but signaling (pRPA2S33) is reduced (**Supplementary Fig.3d, Fig. 2a**). In contrast, TOPBP1-dependent ATR recruitment and signaling appear to remain active (marked by enhanced association of RAD9 and elevated pCHK1 levels). Thus, upon acute ATRi treatment or ETAA1 loss, ATR signaling proceeds preferentially through the RAD9-TOPBP1 activation platform. These findings raise the possibility that ATR inhibition alters the relative contribution of ETAA1- versus TOPBP1-mediated modes of ATR signaling. Future studies will be aimed at determining the contribution of RAD9 loading, the dependence on the PCNA-RFC axis, and the involvement of the canonical phospho-dependent docking mechanism in ATR activation and signaling.

Because all clinical ATR inhibitors ^28^ target the ATR catalytic pocket, kinase inhibition would be expected to suppress downstream signaling regardless of the upstream activator. However, our data suggested that TOPBP1-driven ATR-CHK1 signaling remains relatively refractory to acute ATRi treatment in cells. To investigate this apparent paradox, we first compared ATRi efficacy on activator -bound ATR-ATRIP complexes *in vitro*. We performed ATR kinase assays using the recombinant TOPBP1 activation domain (AAD) and an ETAA1-AAD fragment, both purified from E. coli. Consistent with previous reports, both TOPBP1- and ETAA1-activated ATR complexes robustly stimulated ATR kinase activity *in vitro* (**Supplementary Fig. 3e**). Moreover, increasing concentrations of two structurally distinct ATR inhibitors, BAY1895344 and VE-822, efficiently suppressed kinase activity in both complexes (**Supplementary Fig. 3e**).

In contrast, ATR inhibitors appeared less effective against TOPBP1-dependent ATR-CHK1 signaling in cells. TOPBP1-ATR signaling has been shown to assemble into nuclear condensates, which function as signaling hubs that amplify ATR activity required for CHK1 phosphorylation, and single amino acid substitutions that disrupt condensation also disrupt ATR-CHK1 signaling ^29^. We hypothesized that condensate formation may reduce the effectiveness of small-molecule ATR inhibitors. To test this possibility, we disrupted TOPBP1 condensates using AZD2858, a small molecule previously identified in an optogenetic screen as an inhibitor of TOPBP1 condensation^30^. Notably, co-treatment with AZD2858 and ATR inhibitors significantly suppressed ATRi-induced paradoxical CHK1 phosphorylation in ETAA1-deficient cells (**Fig. 3g**). Biochemical pull-down of ATR-ATRIP complexes from chromatin fractions revealed sustained ATR-TOPBP1 association following combined treatment (**Fig. 3h**), but loss of pCHK1 signal. Thus, AZD2858 acts at the level of higher-order assembly rather than the binary TOPBP1-ATR interaction. Read alongside the *in vitro* kinase data, this raises the possibility that while ATR inhibitor suppresses basal ATR activity, condensate-mediated amplification of CHK1 signaling is comparatively refractory to it. These results reveal a previously unappreciated difference in ATR inhibitor susceptibility between the two major ATR activation pathways in cells, a distinction that is not evident *in vitro*.

### The N-terminal HEAT repeat region of ATR regulates ETAA1 binding and the ATRi-mediated response

Although ETAA1 and TOPBP1 both act as allosteric activators of ATR, the precise molecular interfaces underlying their engagement remain undefined due to the lack of high-resolution structural information. Prior studies have implicated the ATR C-terminal PRD region as a key determinant of TOPBP1-mediated ATR activation^31^. The ATR-activation domain (AAD) of ETAA1 was identified based on conserved functional similarity to the TOPBP1 AAD, including a critical tryptophan residue required for ATR activation^15,21^. These observations suggest that ETAA1 and TOPBP1 may engage overlapping or closely related regions within ATR to promote kinase activation. To map potential interfaces between ATR and its activators, we used AlphaFold3 (AF3) modeling as a hypothesis-generating approach. Notably, AF3 models predicted two high-confidence interfaces between the AAD of each activator (ETAA1 or TOPBP1) and ATR (**Fig. 4a,b and Supplementary Fig. 4a-d**). These interfaces include a short β-sheet and an α-helix forming protein backbone and hydrophobic interactions, respectively (**Fig. 4a**). Although the extended β-sheet interactions are conserved between ETAA1 and TOPBP1, the surfaces engaging the α-helices in ATR are distinct. This distinction enabled us to design a separation-of-function mutation in ATR (L1053R and I1096R) that selectively impaired ETAA1 binding, while preserving TOPBP1 interaction (**Fig.4c**). Additionally, we mutated ATR residues (Y1462 and K1463) involved in the extended β-sheet interactions (containing the conserved tryptophan residue) to disrupt the interaction between ATR and its activators as predicted by AF3 (**Supplementary Fig.4c,d**). This mutant did not impact ATR interaction with either ETAA1 or TOPBP1-; as discussed below. Cryo-EM structures released since our submission indicate that this interface contributes to ATR activation rather than to stable activator binding. Comparison of *in vitro* kinase activity between wild-type ATR^WT^ and the ATR^L1053R/I1096R^ mutant demonstrated that the mutant retained basal kinase activity comparable to that of wild-type ATR **(Fig. 4d**). In contrast, ETAA1-AAD-dependent stimulation was significantly reduced, indicating a selective defect in activator-mediated kinase activation rather than intrinsic catalytic activity (**Fig. 4d**). This mutational analysis predicted a unique ETAA1–ATR contact site within the ATR HEAT repeat domain that may couple ETAA1–ATR binding to ATR conformational control and kinase activation. Chromatin-associated CHK1 phosphorylation in cells expressing these ATR interface mutants is shown in **Supplementary Fig.4e**.

**Figure 4.**
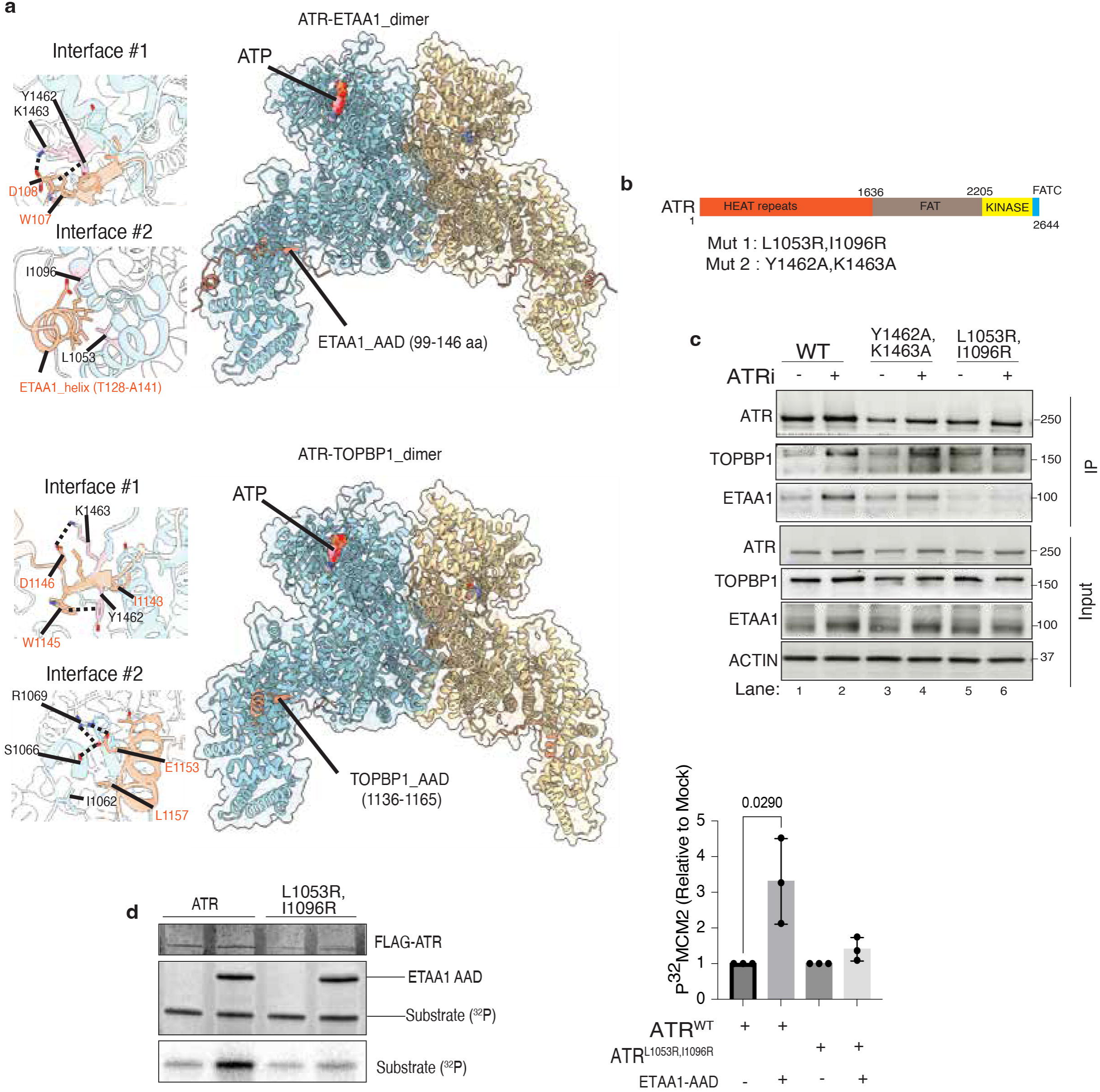
The N-terminal HEAT repeat region of ATR regulates ETAA1 binding and the ATRi-mediated response. **a,** Structural models of ATR-dimer (blue-wheat) in complex with the ATR activation domain (AAD) of ETAA1 (orange, top) or TOPBP1 (orange, bottom), highlighting a conserved binding interface involving β-sheet residues (Y1462A, K1463A) and unique ETAA1-specifc α-helix residues (L1053R, I1096R). The conserved tryptophan residue (W107) critical for ATR activation is shown in red, illustrating shared and distinct features of ETAA1- versus TOPBP1-mediated engagement. b, Schematic depicting the domain architecture of full-length ATR and the predicted interfaces mediating interaction with ETAA1 and TOPBP1.c, Co-immunoprecipitation of chromatin-associated ATR–ATRIP complexes from FLAG-ATR–expressing HEK293T cells carrying wild-type ATR or the indicated ATR interface mutants (Y1462A/K1463A or L1053R/I1096R), treated with or without ATRi (500 nM, 3 h). Immunoprecipitated complexes were analyzed by immunoblotting with the indicated antibodies. Immunoblot and co-immunoprecipitation experiments are representative of n = 2–3 biologically independent experiments with similar results.d, Purified wild-type or ATR mutant (L103R/I1096R) ATR-ATRIP complexes were incubated with GST-ETAA1 purified from E. coli, substrate, and γ-^32P-ATP. Reactions were analyzed by SDS-PAGE followed by Coomassie blue staining or phosphorimaging-based quantification of substrate phosphorylation. Relative ATR kinase activity was normalized to the control reaction (n = 3 independent experiments). Significance was assessed using the Mann-Whitney test.

### ETAA1 loss and ATRi treatment generate distinct TOPBP1-activating DNA platforms

ATR activation in cells is coordinated by RS-dependent DNA structures that recruit ATR through ETAA1 and TOPBP1. The increased abundance of TOPBP1-ATR complexes and sustained ATR signaling observed in ETAA1-deficient or ATRi-treated cells prompted us to investigate the underlying source of RS^1^. Because both ETAA1-loss ^15^ and ATR inhibitors promote unscheduled origin firing, we reasoned that aberrant initiation and frequent fork stalling in ETAA1-deficient cells generate DNA platforms that preferentially engage TOPBP1-dependent ATR activation. Supporting this model, co-treatment with the CDC7 inhibitor (XL413) suppressed origin firing and completely abolished ATRi-induced pCHK1 in ETAA1-deficient cells (**Fig.5a**). Consistent with elevated intrinsic fork stress, ETAA1-deficient cells displayed significantly slower replication-fork progression under basal conditions than wild-type cells, indicative of increased fork stalling (**Fig. 5b**). While ATR inhibition led to a further reduction in fork speed in wild-type cells, ETAA1^⁻/⁻^ cells showed no additional slowing, suggesting that loss of ETAA1 imposes a baseline replication constraint that limits further ATRi-induced fork deceleration (**Fig. 5b**). Given that ETAA1 loss markedly slowed fork progression, we next examined replication fork architecture at higher resolution by electron microscopy (EM). ETAA1-deficient cells exhibited significantly elevated levels of reversed replication forks under basal conditions relative to wild-type cells (**Fig.5c,d**). Fork reversal is a key protective mechanism that converts stalled forks into four-way Holliday-junction-like structures minimizing DNA breakage ^32-34^. The formation of reversed forks could also provide active signaling platforms that efficiently engage the ATR–TOPBP1 axis by presenting both RPA-coated ssDNA and a DNA junction architecture suitable for TOPBP1-mediated ATR activation^35,36^. Upon ATRi treatment, reversed fork structures were reduced in wild-type cells but remained partially persistent in ETAA1-deficient cells (**Fig.5d**), suggesting that ETAA1 deficient cells were refractory to ATRi mediated suppression of fork reversal.

**Figure 5.**
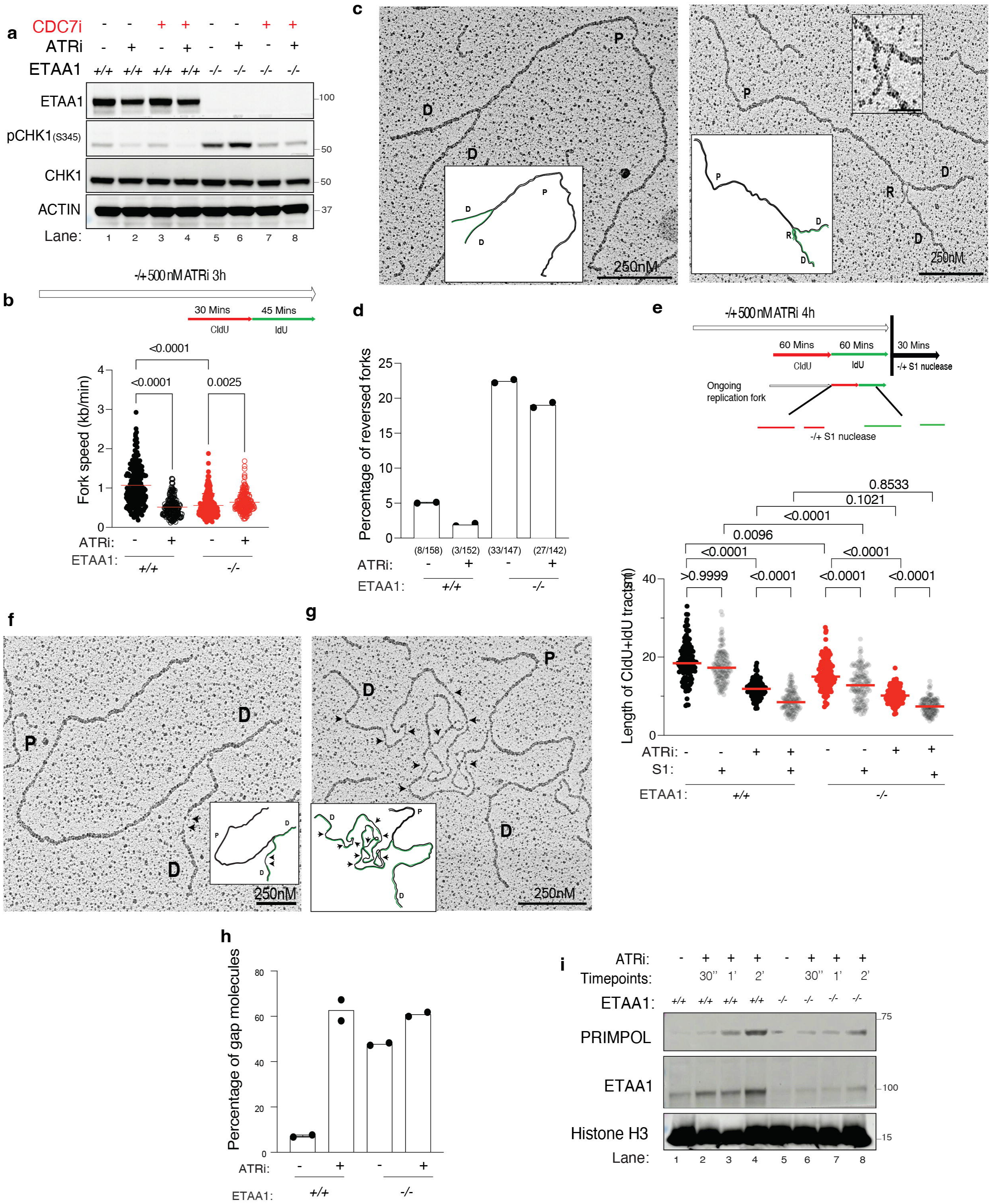
ETAA1 loss induces TOPBP1–ATR-activating DNA structures. a, Immunoblot analysis of RPE1 p53 -/- parental and ETAA1 -/- cells treated with ATR inhibitor (ATRi; BAY1895344, 500 nM, 3 h) alone or in combination with CDC7 inhibitor (CDC7i; 5 μM, 3 h).b, Schematic representation of the DNA fiber assay. RPE1 p53 -/- parental and ETAA1 -/- cells were treated with or without ATRi (500 nM, 3 h), sequentially labeled with the thymidine analogs CldU and IdU, and processed for DNA fiber analysis. n= 3 biological repeats. c, Representative electron microscopy (EM) images of a normal replication fork (left) and a reversed replication fork (right). P, parental strand; D, daughter strand; R, reversed arm. Scale bars, 250 nm (outer) and 100 nm (zoom-in). Insets show schematic representations of the fork structures analyzed, with parental strands depicted in black and nascent DNA in green.d, Quantification of reversed replication forks as a percentage of total forks analyzed in RPE1 p53 -/- parental and ETAA1 -/- cells treated with ATRi (500 nM, 3 h). Data represent mean ± s.e.m. from n = 2 biologically independent experiments; 150 forks per condition were scored. Statistical significance was assessed using two-tailed unpaired Student’s t-tests. e, Schematic and quantification of the S1 nuclease DNA gap assays for the length of dual-color tracts in indicated cells with or without ATR inhibitor treatment (500nM, 4hr). Data are measured from two independent experiments. Each dot represents 1 DNA fiber. Red bars represent the median numbers of each group. Statistical analysis according to Kruskal–Wallis test followed by Dunn’s test. f,g, Representative EM images of ssDNA gaps on daughter strands. Black arrows indicate ssDNA gaps. P, parental strand; D, daughter strand. Scale bar, 250 nm. Insets highlight ssDNA gaps quantified on daughter strands.h, Quantification of ssDNA gaps on daughter strands as percentage of gap molecules. Data represent mean ± s.e.m. from n = 2 biologically independent experiments, with at least 70 forks analyzed per condition. Mann-Whitney test i, Time-course immunoblot analysis of chromatin fractions from HEK293T parental and ETAA1 -/- knockout cells treated with ATRi (BAY1895344, 500 nM).

To determine whether persistent fork reversal contributes to the paradoxical ATRi-induced pCHK1 signal, we depleted the fork remodelers SMARCAL1 or ZRANB3 to restrict fork reversal ^37,38^. Surprisingly, suppression of fork reversal increased rather than decreased pCHK1 levels in ETAA1-deficient cells upon ATRi treatment, arguing against fork reversal as the primary source of CHK1 signaling under these conditions (**Supplementary Fig. 5a**). PRIMPOL-mediated repriming enables replication forks to bypass replication-blocking lesions and continue elongation while leaving behind post-replicative ssDNA gaps. Previous studies have demonstrated that ATR inhibition suppresses fork reversal by promoting PRIMPOL-dependent repriming and the formation of post-replicative ssDNA gaps^39^. These gaps can serve as structural platforms for TOPBP1-dependent ATR activation. Consistent with this model, depletion of PRIMPOL attenuated the ATRi-induced pCHK1 response **(Supplementary Fig. 5a)**, suggesting that repriming-associated DNA structures, rather than reversed forks, underlie the paradoxical activation of CHK1.

We therefore examined ssDNA gap formation. DNA fiber assays combined with S1 nuclease digestion and EM analyses revealed significantly elevated basal levels of ssDNA gaps in ETAA1-deficient cells compared with wild-type cells (**Fig. 5e-h**). ATR inhibition induced robust gap formation in both genotypes (**Fig. 5e**); however, quantitative EM analyses revealed distinct patterns of ssDNA gap formation in ETAA1-deficient cells (**Fig. 5f,g**) and striking differences in the magnitude of this response. Whereas wild-type cells exhibited an approximately 9-fold increase in ssDNA gaps following ATR inhibition, ETAA1-deficient cells displayed only a modest ∼1.2-fold increase above their already elevated basal levels (**Fig. 5h**). Similarly, ssDNA gap length behind replication forks increased substantially in ATRi-treated wild-type cells but was only minimally affected in ETAA1-deficient cells (**Supplementary Fig. 5b**). Consistent with this ATRi-treated wild-type cells accumulated substantially higher levels of γH2AX than ETAA1^⁻/⁻^ cells (**Supplementary Fig. 5c**), indicating that extensive gap formation correlates with increased DNA damage. Notably, ETAA1-deficient cells exhibited elevated basal levels of ssDNA gaps at reversed fork structures and did not further increase following ATR inhibition (**Supplementary Fig. 5d**). This raises the possibility that gaps arising in the context of constitutively reversed forks are less prone to triggering DNA damage responses or cytotoxic lesions than the extensive de novo gap formation induced by ATR inhibition in wild-type cells. Next, we examined repriming efficiency directly, time-course analysis revealed delayed and reduced recruitment of PRIMPOL to chromatin following ATR inhibition in ETAA1-deficient cells (**Fig. 5i**), indicating that repriming is engaged less efficiently under the conditions in which wild-type cells generate abundant gaps.

Together, these findings reveal that ETAA1 loss fundamentally reshapes the replication stress landscape by promoting fork stalling, persistent fork reversal, and altered ssDNA gap processing. In contrast to wild-type cells, where ATR inhibition induces abundant PRIMPOL-dependent ssDNA gaps that stimulate damage, ETAA1-deficient cells exhibit impaired repriming capacity. These altered replication intermediates provide a mechanistic basis for the differential ATR signaling and cellular responses to ATR inhibition observed upon ETAA1 loss.

### ETAA1 ATR-activating domain loss limits the antitumor efficacy of ATR inhibition *in vivo* xenograft model

To validate ETAA1-ATR dependent ATRi response *in vivo*, we employed xenograft models generated from parental and ETAA1-ΔAAD HCT116 cells. Because these cell lines are isogenic, differing only at the ETAA1 activation domain, any differences in ATRi sensitivity can be attributed specifically to loss of ETAA1 AAD function. We first conducted pharmacodynamic (PD) analyses to examine ATR pathway engagement in tumor tissues. Mice were treated with an intermittent 37 mg/kg b.i.d. dosing regimen of Elimusertib (BAY1895344) for one week. Notably, parental tumors displayed an overall reduction in full-length ETAA1 protein and mRNA expression following ATRi treatment, whereas truncated ETAA1 protein levels remained unchanged in ETAA1-ΔAAD tumors (**Fig. 6a,b, Supplementary Fig.6a,b**). ATR pathway activity, as measured by pCHK1, showed a heterogeneous increase in parental tumors and persistently elevated levels in ETAA1-ΔAAD tumor lysates (**Fig. 6a, Supplementary Fig.6a,b**).

**Figure 6.**
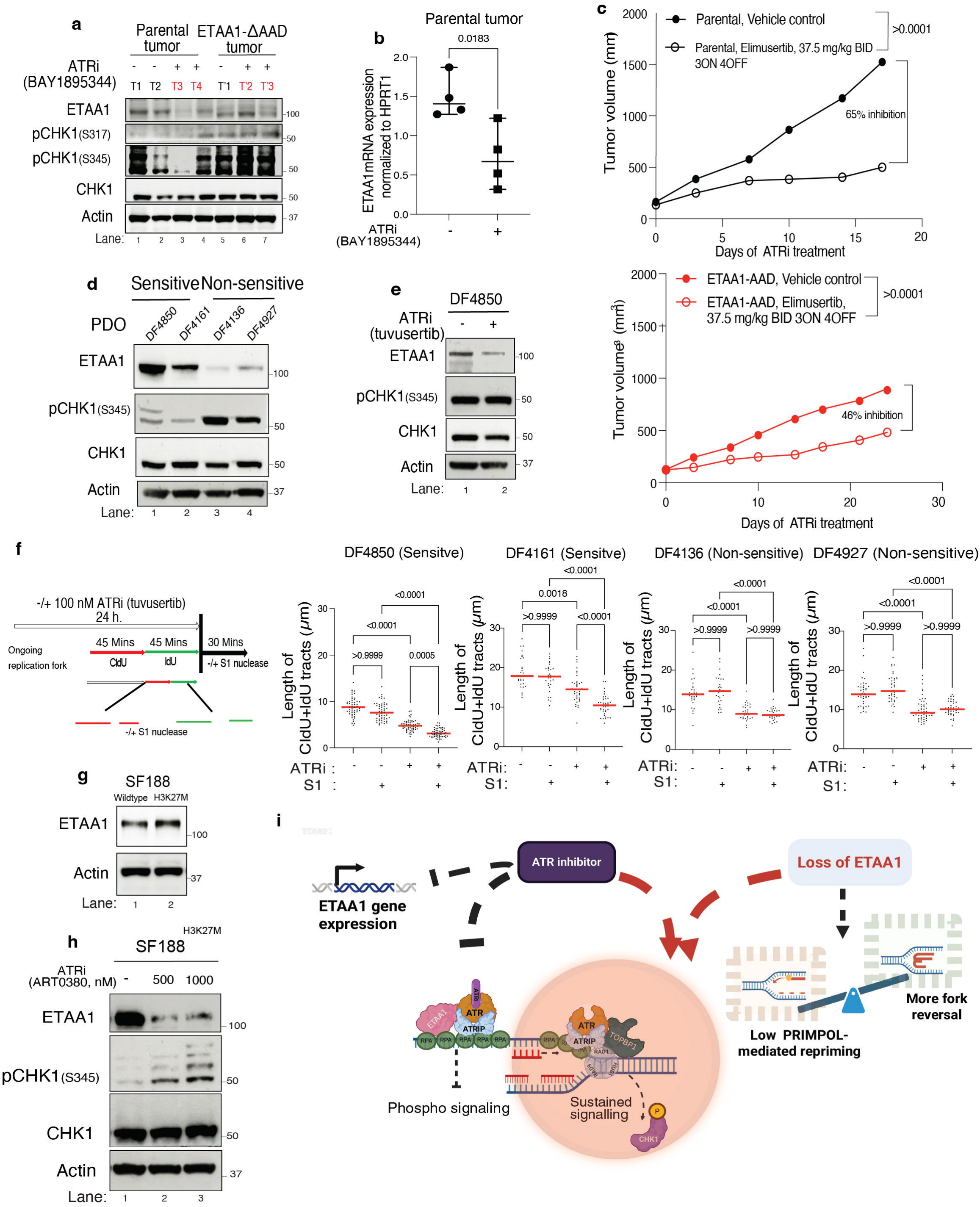
ETAA1-ATR signaling associates with ATR inhibitor response in xenograft models, patient-derived organoids, and diffuse midline glioma cells. a, Immunoblot analysis of tumor lysates derived from HCT116 parental (T) and ETAA1ΔAAD (T′) xenografts treated with vehicle or the ATR inhibitor BAY1895344. b, Quantification of ETAA1 mRNA expression normalized to HPRT1 in HCT116 parental xenograft tumors treated with vehicle or BAY1895344 (40 mg/kg, twice daily; 3 days on/4 days off) till tumor end-point reached. Data are presented as mean ± s.e.m. Each point indicates distict tumors. Mann-Whitney test was performed. c, Tumor growth curves of female nude mice bearing HCT116 parental or ETAA1ΔAAD xenografts treated with vehicle or BAY-1895344 (37 mg kg⁻¹, twice daily; 3 days on, 4 days off). Data are presented as mean tumor volume (mm³) ± s.d. (n = 5 mice per group). Each genotype was normalized to its corresponding vehicle-treated control group. Tumor growth was monitored until all mice in the respective comparison group reached the study endpoint (parental, day 17; ETAA1ΔAAD, day 24). Statistical significance was determined by two-way ANOVA. d, Immunoblot analysis of lysates from high-grade endometrial cancer patient-derived organoids (PDOs) classified as ATR inhibitor-sensitive or -insensitive based on their response to tuvusertib: Sensitive-DF4850, DF4161 (IC₅₀ = 18 nM and 14 nM respectively), Insensitive-DF4136, DF4927 ( IC₅₀ = 399 nM and 500 nM resppectively). e, Immunoblot analysis of lysates from PDO DF4850 following treatment with the ATR inhibitor tuvusertib (100 nM, 24 h). f, Schematic representation and quantification of S1 nuclease DNA gap assays measuring dual-color tract lengths in the indicated PDO models treated with or without tuvusertib (100 nM, 24 h). Data were collected from two independent experiments. Each dot represents an individual DNA fiber; red bars indicate the median. Statistical significance was determined using the Kruskal-Wallis test followed by Dunn’s multiple-comparison test. g, Immunoblot analysis of lysates from an isogenic human diffuse midline glioma (DMG) cell model (SF188) expressing either wild-type histone H3 or H3K27M. h, Immunoblot analysis of SF188 cell lysates following treatment with increasing concentrations of the ATR inhibitor ART0380 for 48 h. i, Proposed model illustrating that ATR inhibitors suppress ETAA1-mediated ATR-ATRIP signaling while relatively preserving TOPBP1-dependent ATR activation, thereby sustaining CHK1 signaling. Loss of ETAA1 rewires the replication stress response by reducing PRIMPOL-mediated repriming and promoting replication fork reversal, limiting ATRi-induced ssDNA gap formation and contributing to ATR inhibitor resistance.

Immunofluorescence analysis of tumor sections showed similar trend in pCHK1 S317 in parental and ETAA1-ΔAAD tumors, consistent with sustained TOPBP1-dependent ATR activation and suggesting only partial inhibition of ATR signaling *in vivo* **(Supplementary Fig.6c)**. In agreement with our cell-based studies, parental tumors exhibited an increase in γH2AX-positive cells upon ATRi treatment, whereas ETAA1-ΔAAD tumors showed reduced γH2AX induction (**Supplementary Fig.6d**). Parental tumors also showed elevated TUNEL positivity, consistent with greater apoptotic cell death and supporting the interpretation that higher replication-associated DNA damage underlies ATRi sensitivity in the parental line (**Supplementary Fig.6d**).

Finally, tumor growth studies demonstrated a strong antitumor response in parental HCT116 xenografts treated with ATRi, in contrast to the substantially attenuated response observed in ETAA1-ΔAAD tumors (**Fig.6c, Supplementary Fig.6e**). Together, the pharmacodynamic and tumor-growth data demonstrate that loss of the ETAA1 ATR-activating domain diminishes ATRi-driven antitumor activity by blunting ATR pathway inhibition and reducing replication-stress–induced cytotoxicity *in vivo*.

### ETAA1 expression associates with ATR inhibitor response in endometrial patient-derived organoids and diffuse midline glioma cells

To evaluate the clinical relevance of ETAA1 in ATR inhibitor responses, we first examined publicly available cancer genomic datasets. Analysis of TCGA and cBioPortal datasets revealed substantial tumor type-specific variation in ETAA1 expression and copy number status, with ovarian, breast, and lung cancers displaying frequent ETAA1 amplification and elevated ETAA1 mRNA expression (**Supplementary Fig. 7a,b**). Consistent with a functional role for ETAA1 in ATR signaling, analysis of the Cancer Dependency Map demonstrated a positive correlation between ETAA1 expression, ETAA1 dependency, and sensitivity to ATR inhibition (Ceralasertib) (**Supplementary Fig. 7c,d**), suggesting that tumors with elevated ETAA1 levels may be particularly reliant on the ATR pathway.

To directly assess the relationship between ETAA1 expression and ATR inhibitor sensitivity in clinically relevant models, we analyzed a panel of high-grade endometrial cancer patient-derived organoids (PDOs), including serous, carcinosarcoma, and clear-cell subtypes, malignancies characterized by elevated levels of replication stress^40,41^. Four PDO models were evaluated: DF4850 and DF4161, which were highly sensitive to the ATR inhibitor tuvusertib (IC₅₀ < 20 nM), and DF4136 and DF4927, which exhibited relative resistance (IC₅₀ > 300 nM). Notably, ETAA1 protein abundance strongly correlated with ATRi sensitivity across the organoid panel (**Fig. 6d**). The tuvusertib-sensitive PDOs expressed high levels of ETAA1 and exhibited relatively low basal CHK1 phosphorylation, whereas resistant PDOs displayed lower ETAA1 expression accompanied by elevated basal pCHK1 levels (**Fig. 6d**). These findings are consistent with our mechanistic observations that reduced ETAA1 expression promotes compensatory TOPBP1-dependent ATR signaling and sustained CHK1 activation. Moreover, ATR inhibitor treatment resulted in a marked reduction of ETAA1 protein levels in the sensitive PDO model DF4850 (**Fig. 6e**), mirroring the pharmacodynamic response observed in ETAA1-proficient xenograft studies. We next examined replication stress responses following ATR inhibition. Consistent with observations in cell-line models, ATR inhibitor treatment induced robust ssDNA gap formation in ETAA1-high, ATRi-sensitive organoids (**Fig. 6f**). In contrast, ETAA1-low, ATRi-resistant PDOs demonstrated no increase in ssDNA gap accumulation following ATR inhibition, despite comparable drug exposure (**Fig. 6f**). These results suggest that ETAA1-high tumors retain the capacity to generate the extensive PRIMPOL-dependent ssDNA gaps associated with ATRi-induced replication stress and genome instability.

To extend these observations beyond endometrial cancer, we examined diffuse midline glioma (DMG), an aggressive pediatric brain tumor driven by the H3K27M oncohistone. H3K27M-positive tumors exhibit elevated basal replication stress and a heightened dependency on ATR signaling for survival^42^. In an isogenic human cell system, H3K27M-expressing cells were markedly more sensitive to the ATR inhibitor alnodesertib (ART0380) than their wildtype counterparts ^42^. Notably, we found that H3K27M cells expressed substantially higher levels of ETAA1 protein (**Fig. 6g**). Furthermore, ATRi-ART0380 treatment induced a pronounced reduction in ETAA1 protein abundance in both a dose- and time-dependent manner in H3K27M cells (**Fig. 6h, Supplementary Fig. 7e**), paralleling the pharmacodynamic response observed in xenograft tumors, HCT116 cell line, and ATR inhibitor-sensitive endometrial patient-derived organoids (**Fig. 6a,e, Supplementary Fig. 6a,Supplementary Fig. 7f**). Notably, ATR inhibition suppresses ETAA1 expression through a transcriptional mechanism rather than solely through post-translational regulation (**Supplementary Fig.7g,h**). In contrast, the ETAA1 AAD-deletion mutant protein was unaffected by ATRi (**Supplementary Fig. 7f**). These observations support a model in which ETAA1 status stratifies tumors according to their mode of ATR pathway utilization and may help identify patients most likely to benefit from ATR-targeted therapies.

## Discussion

Our findings establish a model in which ATRi efficacy is fundamentally shaped by which allosteric activator engages ATR. In cells, ETAA1-dependent ATR signaling is efficiently suppressed by ATRi, whereas TOPBP1-dependent signaling is relatively preserved (**Fig. 6i**). Both ETAA1 loss and acute ATRi exposure generate distinct replication intermediates that converge on a platform shift toward TOPBP1–9-1-1 activation, sustaining residual CHK1 phosphorylation and supporting continued cellular proliferation. By defining this imbalance, our work provides a conceptual framework for the heterogeneous clinical responses to ATR inhibitors and identifies the activator landscape, rather than ATR catalytic activity *per se*, as a critical determinant of ATRi sensitivity.

ETAA1 is recruited to chromatin through direct binding to RPA-coated ssDNA ^15^, allowing it to sense replication stress immediately upon fork stalling and to activate ATR across a broad range of DNA-mediated processes. In contrast, TOPBP1 recruitment requires loading of the 9-1-1 clamp onto a free 5′ ssDNA–dsDNA junction ^18^, restricting its access to a narrower set of structured replication intermediates. ATR Thr1989 phosphorylation is thought to reflect ATR-ATRIP loading and clustering at RPA-coated ssDNA, an event that precedes and is mechanistically distinct from TOPBP1 engagement ^43,44^. Consistent with this framework, basal Thr1989 phosphorylation is largely insensitive to RAD9 depletion yet is lost upon ETAA1 deletion (**Fig. 2a,b, and d**). These findings place ETAA1 upstream of ATR autophosphorylation, promoting ATR-ATRIP assembly and clustering at sites of endogenous ssDNA, and position it as the principal allosteric partner of ATR during both unperturbed S-phase progression and mild-to-moderate ssDNA-associated stress, whereas TOPBP1 dominates only when severe or persistent stress generates abundant 9-1-1–licensed junctions. Consistent with this hierarchy, multiple studies have shown that ETAA1 loss phenocopies many cellular effects of acute ATR inhibition, supporting a model in which ATRi may engage and suppress signaling from the ETAA1-bound ATR–ATRIP complex ^15,16,21,22,45^.

*In vitro* kinase assays demonstrated comparable inhibition of ATR-ATRIP complexes activated by either ETAA1 or the TOPBP1 AAD (**Supplementary Fig.3e**). However, our cellular data argued otherwise: TOPBP1-dependent ATR-CHK1 signaling persisted despite acute ATR inhibitor treatment. Mechanistically, we found that ATR-TOPBP1 signaling condensates were in cells comparatively refractory to ATR inhibition, and disruption of TOPBP1 assembly attenuated residual pCHK1 signaling (**Fig. 3g**). These findings suggest that spatial organization of ATR signaling, rather than intrinsic kinase inhibition, underlies persistent pathway activity. More broadly, they raise the possibility that co-targeting TOPBP1-mediated signaling hubs could enhance ATR inhibitor efficacy and mitigate the heterogeneous responses observed in the clinic.

Although ETAA1 loss and ATR inhibition converge on TOPBP1-dependent ATR–CHK1 signaling, the two are not equivalent at the molecular level; they arise from distinct replication stress architectures. The former removes an activator, while the latter reduces activity of ETAA1-ATR-ATRIP complex on RPA-coated ssDNA. Thus, the distinct replication intermediates they generate differentially engage TOPBP1-dependent signaling. Consistent with this model, electron microscopy reveals that ETAA1 loss primarily slows fork progression and promotes fork reversal, a protective configuration that generates RPA-coated ssDNA and a 5′ junction ideally suited for TOPBP1–9-1-1 engagement. The persistence of fork reversal in ETAA1-deficient cells despite ATR inhibition may underlie their resistance. In contrast, acute ATR inhibition promotes PRIMPOL-dependent repriming and extensive ssDNA gap accumulation; this gap response is attenuated in an ETAA1-deficient background, because of low-repriming efficiency (**Fig. 5i**). Together, these findings suggest that ATRi resistance in ETAA1-deficient cells is associated with enhanced fork reversal and limited ATRi-induced PRIMPOL-mediated gap formation (**Fig. 6i).** This rewiring shifts DNA damage tolerance away from gap accumulation toward fork remodeling.

ssDNA gaps are increasingly viewed as a pharmacodynamic biomarker for DDR-targeted agents ^46^, but our data argue that the stress-induced change in gap burden, rather than baseline, dictates therapeutic outcome. Because CHK1 itself drives PRIMPOL-mediated repriming^47^, residual TOPBP1-driven CHK1 activity under ATRi may actively sustain the gap-generating program that fuels its own activation. This provides a mechanistic basis for the synthetic lethality observed with combined ATR and CHK1 inhibition, culminating in replication catastrophe^48^. Consistent with this, ATRi-treated parental tumors accumulate substantially more γH2AX than ETAA1-ΔAAD tumors, directly linking ssDNA gap processing to DNA-damage burden and antitumor response. Tumors with elevated basal stress or prior genotoxic exposure (platinum, PARP inhibitors, other chemotherapeutics) may favor specific activation platforms, so acute treatment in cell lines likely underestimates the activator remodeling that occurs under chronic ATR suppression in patients.

In this study, AF3 models were used only to predict candidate activator interfaces and to guide the design of separation-of-function mutations (L1053R/I1096R). Subsequently released cryo-EM structures of ETAA1–ATR–ATRIP (PDB: 9ZD3) and TOPBP1–ATR–ATRIP (PDB: 9ZD1) show activator-binding interfaces consistent with our predictions within the modeled region. They also reveal additional interfaces in the N-terminal region and activator-induced conformational changes at the active site, neither of which could be inferred from our models. Structures of ATR–ATRIP bound to ATR inhibitors (PDB: 23EY), including elimusertib^49^, show no obvious conformational change relative to the ATPγS-bound structure (PDB: 23FB), suggesting that inhibitor binding is unlikely to alter the activator interfaces substantially, although this remains to be tested directly.

The predicted Y1462A/K1463A mutations did not disrupt ETAA1 or TOPBP1 binding, even though AF3 predicted a conserved β-sheet interface involving these residues. The cryo-EM structures resolve this discrepancy: the β-sheet interface contributes to ATR activation rather than to complex formation, whereas the α-helical segments of the activators provide the principal binding interfaces^25^. Our data agree, that L1053/I1096 weakened ETAA1 binding whereas Y1462A/K1463A did not (**Fig. 4c**). AF3 therefore predicts contact sites but cannot distinguish interfaces that drive binding from those that drive activation. Our study also lacks direct quantitative affinity measurements, and a recent report that the ETAA1 AAD binds ATR with higher affinity than the TOPBP1 AAD raises the possibility that the two activators compete for ATR engagement, which would explain the paradoxical resistance observed following ETAA1 loss. On this view, ETAA1 and TOPBP1 define distinct activation states of ATR rather than acting as redundant stimulators. A final caveat is that both our biochemical studies and the reported cryo-EM structures relied on isolated AAD fragments rather than full-length ETAA1 or TOPBP1^25^, so the observed binding modes may not capture the multivalent or regulatory contacts present in intact activator proteins.

Multiple ATRi are in clinical evaluation, with several entering phase III trials, yet responses remain modest and inconsistent^3^. Monotherapy activity has been largely confined to high-grade serous ovarian carcinoma after PARP inhibitor failure ^50^ and to ARID1A-deficient gynecologic malignancies, where ceralasertib produced objective responses in endometrioid and ovarian clear-cell tumors^51^; berzosertib plus gemcitabine has likewise shown activity in platinum-resistant ovarian cancer ^52^. No integrative biomarker reliably predicts response. Existing candidates, ATM loss, HRD (Homologous Recombination Deficiency), ARID1A mutations, ALT positivity, MYC or CCNE1 amplification, replication-stress signatures, and γH2AX, pCHK1, pKAP1 or RPA readouts, capture indirect correlates of replication stress without interrogating ATR kinase engagement or activator-specific output.

Our data identify ETAA1 as a candidate determinant of that output. Across multiple preclinical models, elevated ETAA1 expressions were tracked with ATRi sensitivity, whereas ETAA1 loss was associated with sustained CHK1 signaling and relative resistance. Because ETAA1 is recurrently amplified in human cancers while homozygous deletion is exceedingly rare (**Supplementary Fig. 7i**), ETAA1 status is best viewed as a high-specificity but low-sensitivity biomarker: loss strongly predicts resistance, whereas proficiency alone is insufficient to predict sensitivity. ETAA1 abundance, ATR–ETAA1 association and ETAA1-dependent substrate phosphorylation may therefore complement existing genomic stratifiers. ETAA1 may also serve as a pharmacodynamic marker of pathway inhibition: ATRi treatment reduced ETAA1 transcript and protein across sensitive endometrial organoid, H3K27M glioma and xenograft models, indicating an ATR-dependent transcriptional program. As with the RTK–RAS–MAPK reactivation that preserves residual pathway flux after MEK or KRAS inhibition ^53,54^, ATRi-induced ETAA1 loss likely represents adaptive rewiring toward TOPBP1-driven activation that progressively erodes inhibitor sensitivity. Because ETAA1 expression is dynamically suppressed by treatment, biomarker assessment will be most informative in pretreatment specimens, and the effects of prior genotoxic therapy on ETAA1 warrant consideration when interpreting biomarker status. More broadly, these findings have direct implications for biomarker development, the sequencing of DDR-targeted therapies, and the rational design of combinations that disable both ATR activation platforms.

## Acknowledgements

We thank members of the Chowdhury laboratory for helpful discussions and critical feedback throughout the development of this work and Dr. Ananya Acharya for reviewing the manuscript. We thank the Lurie Center at DFCI for assistance with the animal xenograft experiment. We thank Dr. Niels Mailand for sharing HCT116 ETAA1^-/-^ cells with us.

## Author contributions

Conceptualization: SR, DC(Chowdhury)

Methodology: SR

Investigation: SR, GL,DV,TM, AS,KC,VA,RK,GVG,AS,PC,EI,AJ,SP

Formal analysis: SR,GL,DV,HN,RK

Funding acquisition: DC(Chowdhury)

Project administration: DC(Chowdhury)

Project Supervision: SR, DC(Chowdhury)

Manuscript writing: SR and DC(Chowdhury) wrote the manuscript with contribution from DC(Cortez), ARC, and PAK

## Data and materials availability

The complete datasets for the findings in this manuscript are available herein or as part of the Supplementary Information. Requests for reagents may be directed to the corresponding authors. Source data are provided with this paper.

---

**Supplementary Figure 1.**
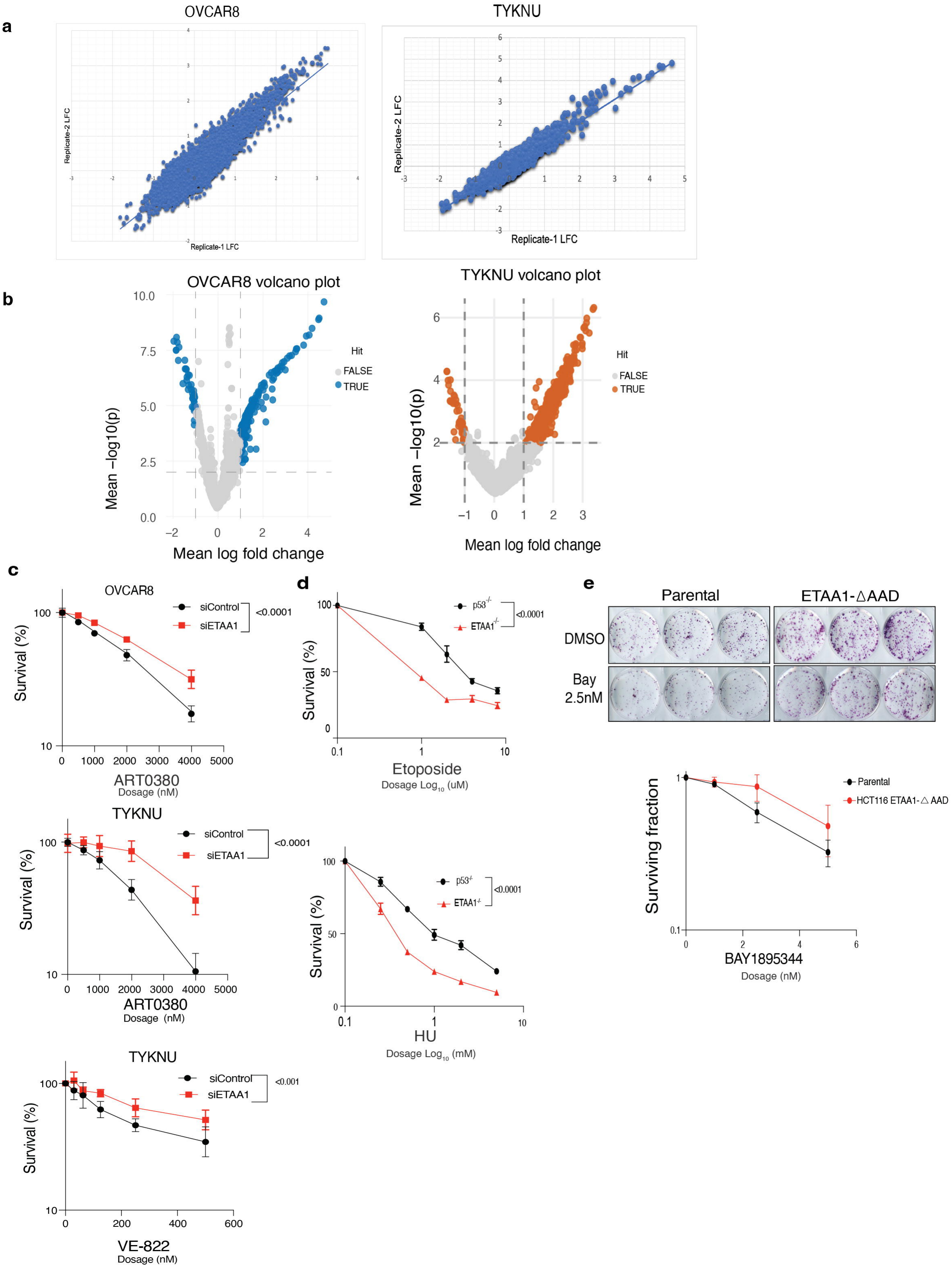
Validation of the CRISPR–Cas9 knockout screen. a, Gene-centric comparison and correlation of average log2_22 fold change (LFC) between ATR inhibitor ^28^–treated and DMSO conditions across two independent replicates in OVCAR8 and TYKNU cell lines.b, Volcano plots showing gene enrichment from CRISPR knockout screens in OVCAR8 (left) and TYKNU (right) cells treated with the ATR inhibitor elimusertib.c, Dose–response viability curves of cells transfected with siControl or siETAA1 and treated with increasing concentrations of the ATR inhibitor ART0380 and VE-822. Data represent mean ± s.e.m. of n = 5 replicates. d, Dose–response viability curves of RPE1 p53−/− and ETAA1−/−knockout clone6 treated with increasing concentrations of etoposide or hydroxyurea (HU). Data represent mean ± s.e.m. of n =5 replicates. e, Representative clonogenic assay images of HCT116 parental and ETAA1ΔAAD cells treated with DMSO (vehicle) or 2.5 nM BAY-1895344. Quantification of clonogenic survival in HCT116 parental and ETAA1ΔAAD cells. Data represent mean ± s.e.m. of n = 3 biologically independent experiments.

**Supplementary Figure 2.**
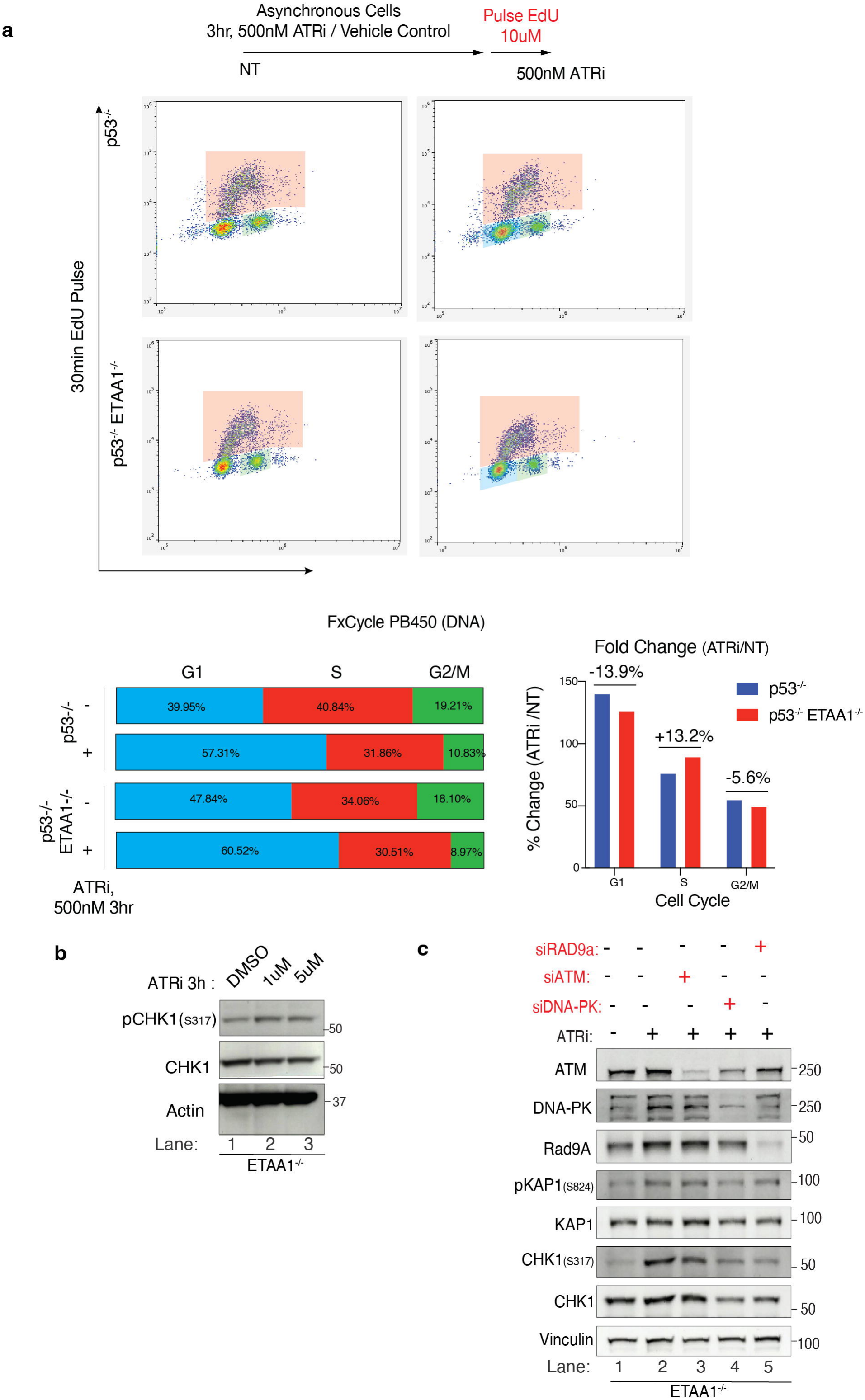
CHK1 phosphorylation is refractory to ATR inhibition and dependent on the RAD9–TOPBP1 axis. a, Flow cytometry analysis of cell cycle distribution using propidium iodide (PI) staining in RPE1 p53 ^-/-^ and ETAA1^−/−^ Clone 6 cells treated with ATR inhibitor (ATRi; 500 nM, 3 h). Relative cell cycle distribution is quantified and presented. b, Dose-dependent immunoblot analysis of CHK1 phosphorylation in RPE1 p53−/− and ETAA1^−/−^cells treated with ATRi (BAY-1895344, 3 h). c, Immunoblot analysis of ETAA1^−/−^ cells transfected with siControl, siRAD9, siATM, or siDNA-PK, followed by treatment with ATRi (500 nM, 3 h). Immunoblot experiments are representative of n = 2–3 biologically independent experiments with similar results.

**Supplementary Figure 3.**
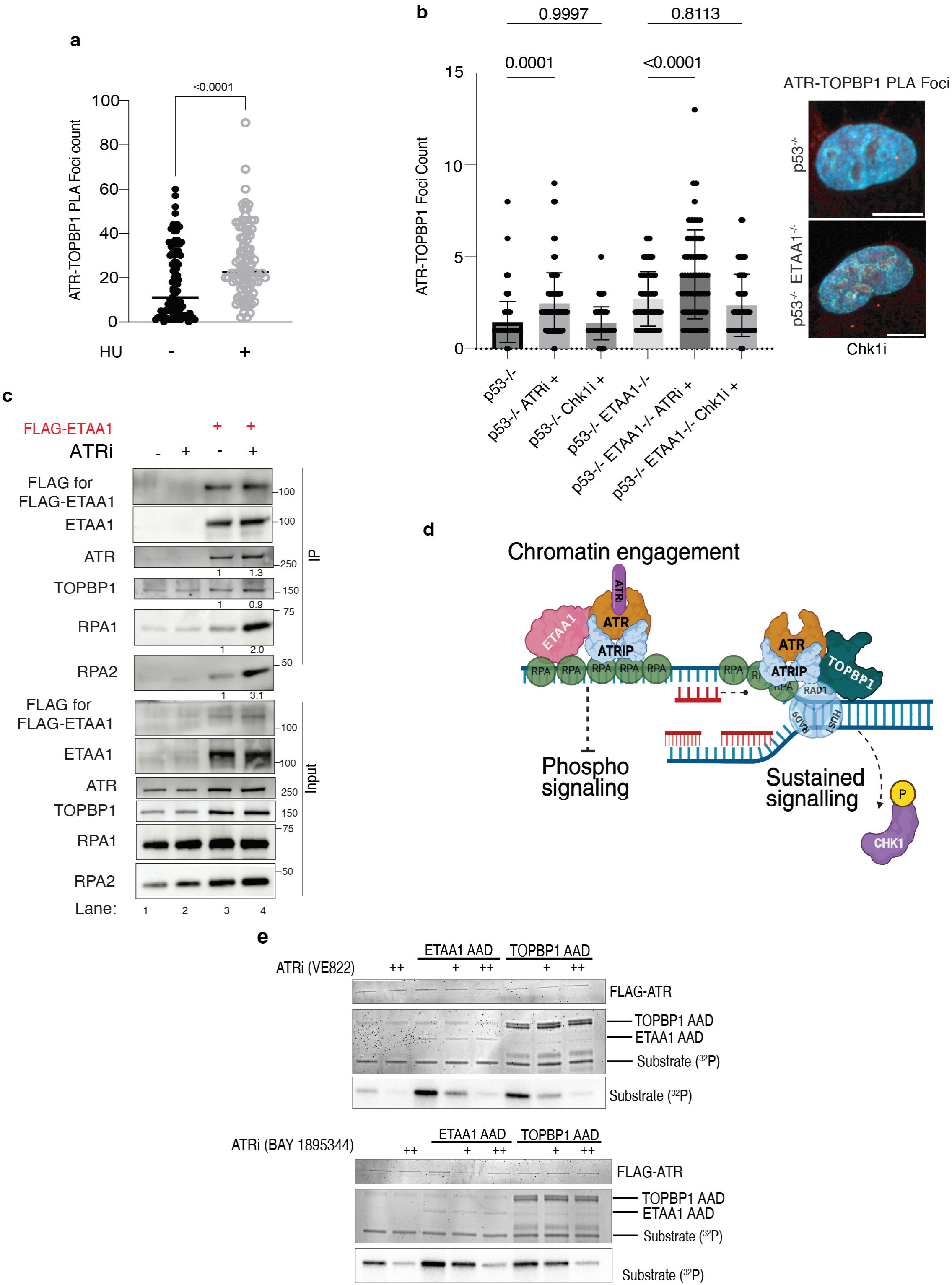
ATR inhibition promotes ATR–TOPBP1 association. a, Quantification of ATR–TOPBP1 proximity ligation assay foci in RPE1 p53^−/−^ cells following hydroxyurea ( 0.5 mM HU for 3 h) treatment. b, Quantification of ATR–TOPBP1 PLA foci in RPE1 p53^−/−^ and ETAA1^−/−^ Clone 6 cells following treatment with a CHK1 inhibitor (CHK1i;CHIR24 125 nM 3 h). Representative images are shown. c, FLAG-ETAA1 was immunoprecipitated from chromatin fractions of HEK293T cells following treatment with vehicle or the ATR inhibitor BAY1895344 (500 nM, 3 h). Immunoprecipitated complexes were analyzed by immunoblotting with the indicated antibodies. Representative Western blot images were quantified and normalized to prey (FLAG-ETAA1) in untreated versus treated samples. Bait and prey signals were also normalized to their respective input samples. d, Model illustrating that ATR inhibition promotes preferential enrichment of ETAA1–ATR–ATRIP complexes on chromatin while functionally suppressing ETAA1-dependent ATR activation and favoring TOPBP1-mediated ATR signaling. e, ATR kinase assays were performed using purified ATR-ATRIP complexes (16 nM) incubated with GST-ETAA1 AAD (5 pmol) or GST-TOPBP1 AAD (30 pmol) purified from E. coli, substrate, and γ-^32P-ATP in the presence of the ATR inhibitors VE-822 (20 or 100 nM) or BAY-1895344 (200 or 1000 nM). Reactions were resolved by SDS-PAGE and analyzed by Coomassie blue staining or phosphorimaging-based quantification of substrate phosphorylation.

**Supplementary Figure 4.**
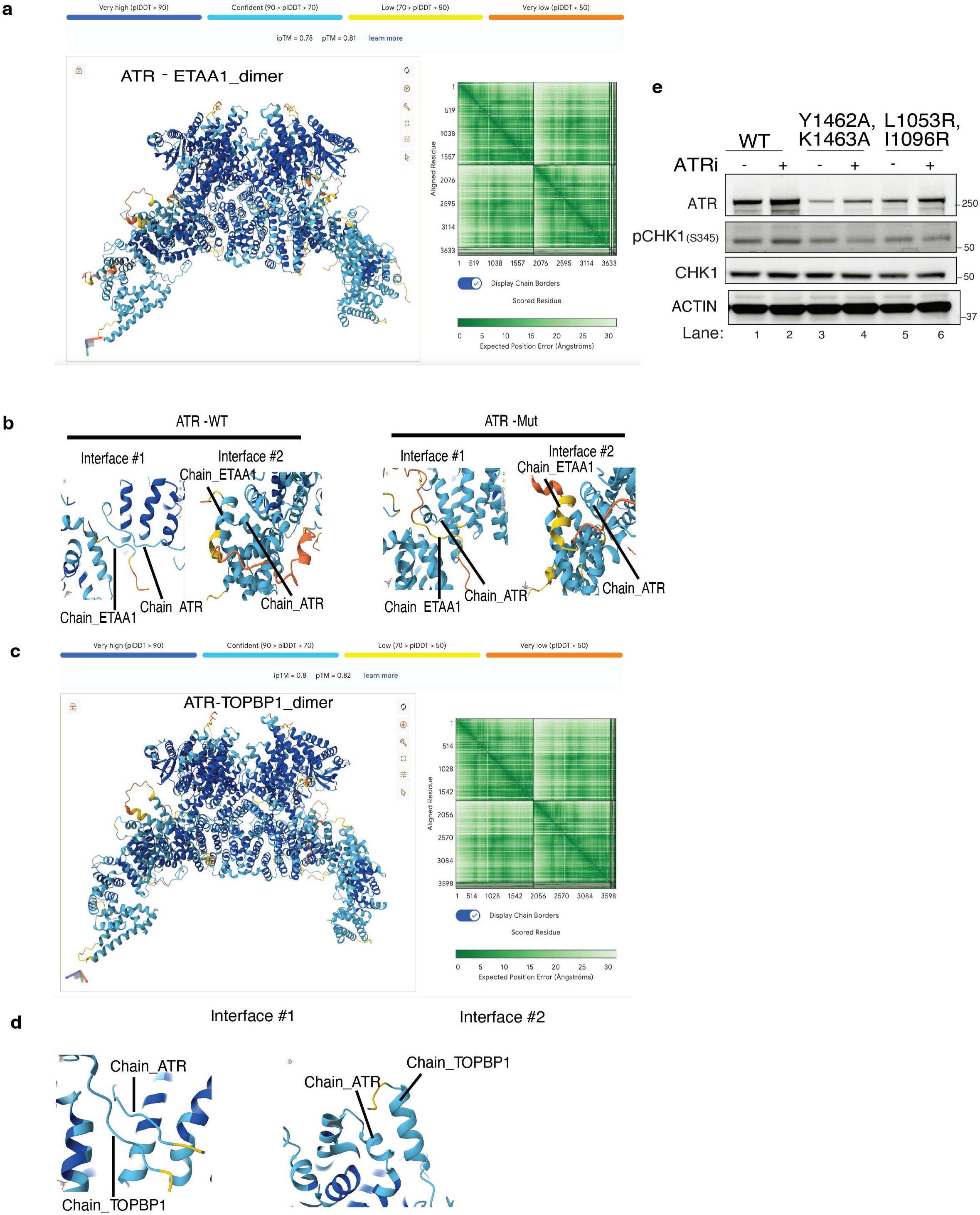
Structure prediction of ATR–ETAA1 and ATR–TOPBP1 interactions. a, AlphaFold3-predicted model of the ATR–ETAA1 dimer, colored by predicted local distance difference test (pLDDT) confidence scores. Interface confidence (ipTM) and predicted TM (pTM) scores are indicated. b, Structural comparison of wild-type (WT) ATR and ATR interface mutants modeled in complex with ETAA1. Models are colored by pLDDT confidence, and two predicted interaction interfaces are highlighted. c, AlphaFold3-predicted model of the ATR–TOPBP1 dimer, colored by pLDDT confidence scores, with ipTM and pTM values indicated. d, Structural comparison of WT ATR and ATR interface mutants modeled in complex with TOPBP1, highlighting predicted interaction interfaces as in b.e, Immunoblot analysis of chromatin-associated CHK1 phosphorylation (pCHK1) in FLAG-ATR–expressing HEK293T cells carrying WT ATR or the indicated ATR interface mutants (Y1462A/K1463A or L1053R/I1096R), treated with or without ATR inhibitor (ATRi; BAY1895344, 500 nM, 3 h).

**Supplementary Figure 5.**
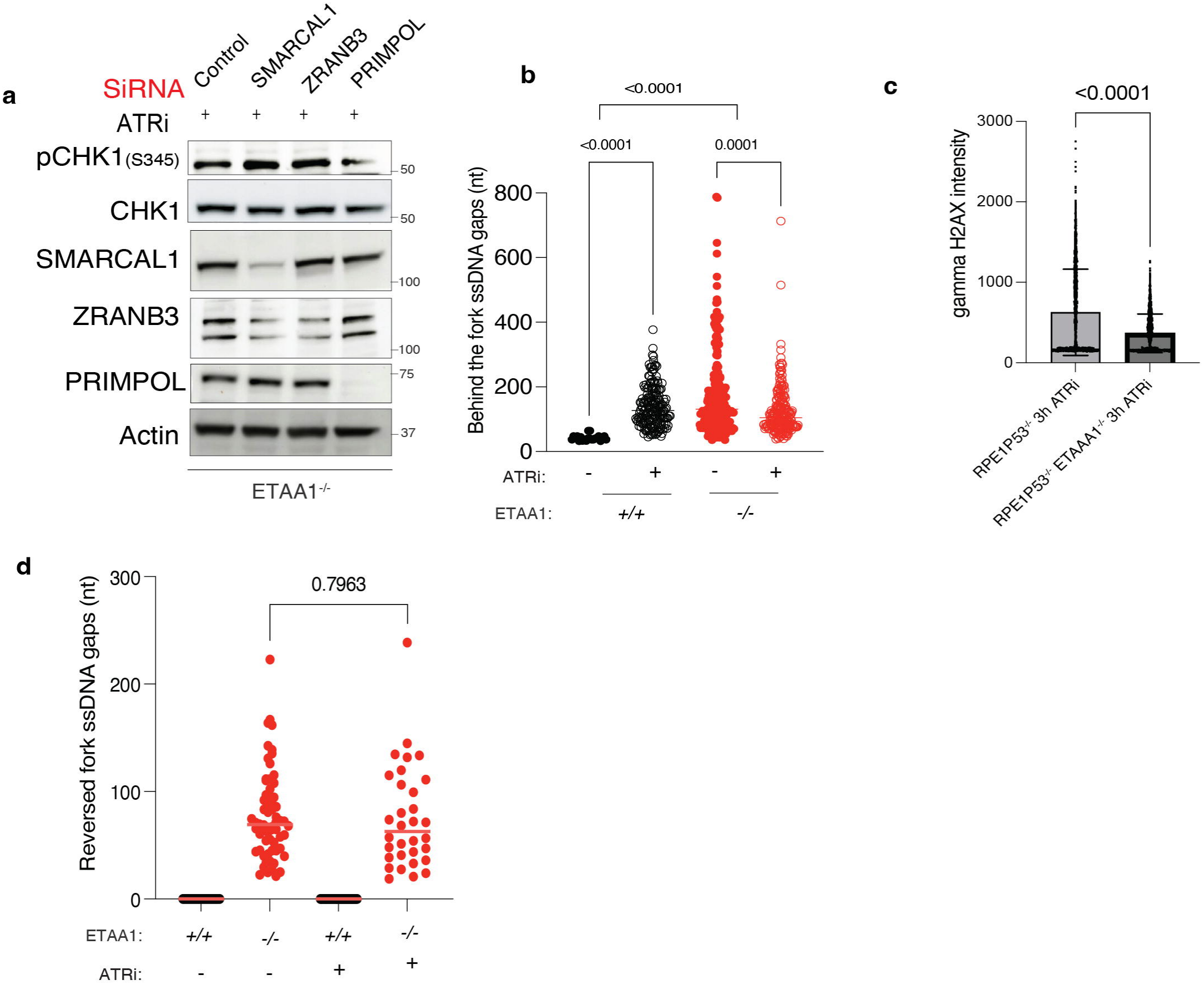
ATRi-induced ssDNA gap structures correlate with paradoxical CHK1 activity and ATR inhibitor response. a, Immunoblot analysis of ETAA1^−/−^ cells transfected with siControl, siSMARCAL1, siZRANB3, or siPRIMPOL for 24hrs, followed by treatment with ATRi (500 nM, 3 h).Immunoblot experiments are representative of n = 2–3 biologically independent experiments with similar results. b, Quantification of ssDNA gap lengths behind the fork per replication fork (in nucleotides) from all forks analyzed. Data represent mean ± s.e.m.; statistical significance was assessed using two-tailed unpaired Student’s t-tests.c, Quantification of γH2AX intensity in RPE1 p53 ^-/-^ and ETAA1^−/−^ cells treated with ATR inhibitor (ATRi; 500 nM, 3 h). Data were pooled from two independent experiments: RPE1 p53^-/-^ n = 1,868 and RPE1 p53^-/-^ ETAA1^-/-^ n = 1,161. A Mann–Whitney test was used, and exact p values have been added to the graph d, Quantification of ssDNA gap lengths at reversed replication fork (in nucleotides) from all forks analyzed. Data represent mean ± s.e.m.; statistical significance was assessed using two-tailed unpaired Student’s t-tests.

**Supplementary Figure 6.**
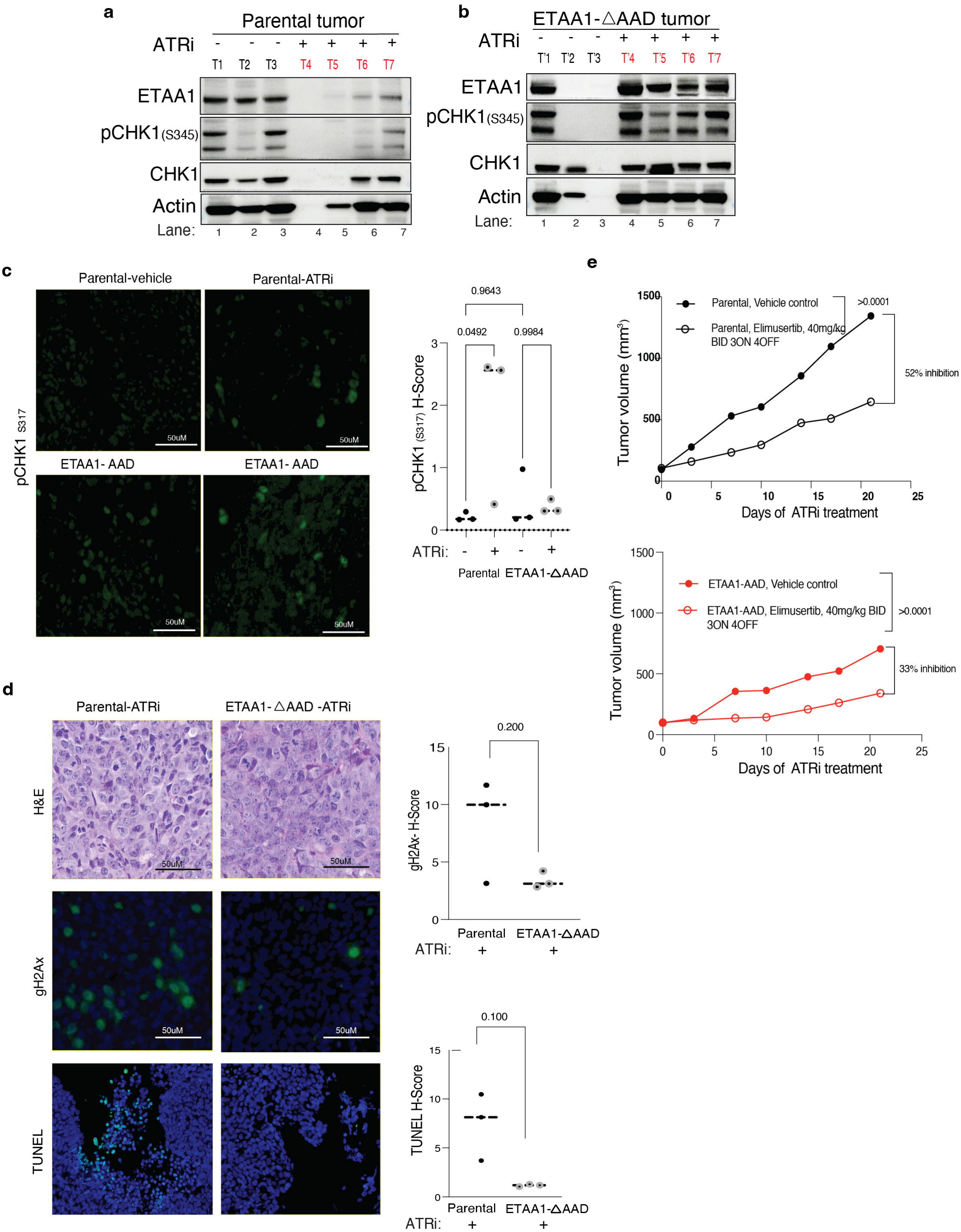
Loss of the ETAA1 ATR-activating domain limits the antitumor efficacy of ATR inhibition *in vivo*. a,b, Immunoblot analysis of tumor lysates derived from HCT116 parental (T) and ETAA1ΔAAD xenografts (T′) treated with vehicle or ATR inhibitor (BAY-1895344). c, Representative immunohistochemical staining for phospho-CHK1 (Ser317) in tumors of the indicated genotypes following 3 days of treatment with BAY-1895344 (37 mg/kg twice daily). Scale bar, 100 μm. Bottom, quantification of staining expressed as H-scores, calculated as (1 × percentage of weak staining) + (2 × percentage of moderate staining) + (3 × percentage of strong staining). Data represent n = 3 biologically independent tumors per group; ****P < 0.0001, one-way ANOVA with Sidak’s correction for multiple comparisons. d, Representative immunohistochemical staining for H&E, γH2AX and TUNEL in tumors of the indicated genotypes following 3 days of treatment with BAY-1895344 (37 mg kg^-1^, twice daily). Scale bar, 100 μm. Quantification of γH2AX and TUNEL staining, expressed as H-scores calculated using the formula: (1 × percentage of weak staining) + (2 × percentage of moderate staining) + (3 × percentage of strong staining). Data represent n = 3 biologically independent tumors per group; ****P < 0.0001, one-way ANOVA with Sidak’s correction for multiple comparisons. e, Tumor growth curves of female nude mice bearing HCT116 parental or ETAA1ΔAAD xenografts treated with vehicle or BAY-1895344 (40 mg/kg, twice daily; 3 days on/4 days off). Data are presented as mean tumor volume (mm3) ± s.d.; n = 5 mice per group. Tumor growth is plotted until no mice in the respective comparison group reached the experimental endpoint (24 days). Statistical significance between groups was assessed using one-way ANOVA.

**Supplementary Figure 7.**
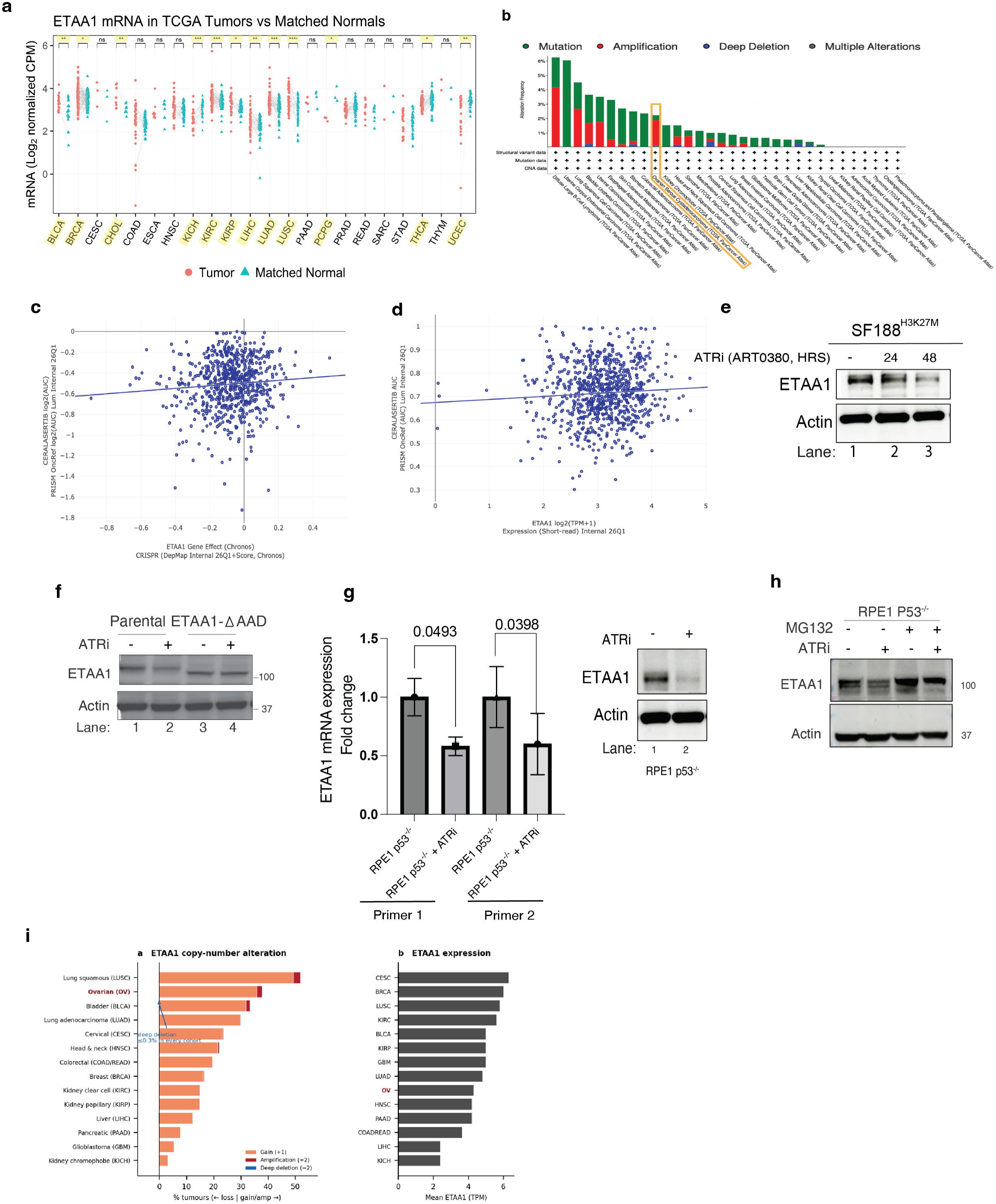
ETAA1 expression correlates with ATR inhibitor sensitivity. a, RNA-sequencing–based expression of ETAA1 across human tumors (pink) and matched normal tissues (blue) from 22 TCGA cancer types. Cancer type abbreviations are as follows: BLCA, urothelial bladder carcinoma; BRCA, breast invasive carcinoma; CESC, cervical squamous cell carcinoma and endocervical adenocarcinoma; CHOL, cholangiocarcinoma; COAD, colon adenocarcinoma; ESCA, esophageal carcinoma; HNSC, head and neck squamous cell carcinoma; KICH, kidney chromophobe; KIRC, kidney renal clear cell carcinoma; KIRP, kidney renal papillary cell carcinoma; LIHC, liver hepatocellular carcinoma; LUAD, lung adenocarcinoma; LUSC, lung squamous cell carcinoma; PAAD, pancreatic adenocarcinoma; PCPG, pheochromocytoma and paraganglioma; PRAD, prostate adenocarcinoma; READ, rectum adenocarcinoma; SARC, sarcoma; STAD, stomach adenocarcinoma; THCA, thyroid carcinoma; THYM, thymoma; and UCEC, uterine corpus endometrial carcinoma. b, Analysis of ETAA1 copy number alterations across TCGA datasets, obtained from cBioPortal. c,d, Correlation analysis of ceralasertib sensitivity with ETAA1 gene dependency (c) and ETAA1 expression (d) across cancer cell lines from the DepMap dataset. Each point represents an individual cell line. e, Immunoblot analysis of SF188 cell lysates following treatment with the ATR inhibitor ART0380 (500 nM) for 24 or 48 h. f, Immunoblot analysis of ETAA1 protein levels in HCT116 parental and ETAA1 ATR-activation-domain deletion mutant cells (ETAA1ΔAAD; Δ76-118) following treatment with vehicle or the ATR inhibitor BAY-1895344 (500 nM, 3 h).g, Quantification of ETAA1 mRNA and protein expression in RPE1 p53^−/−^ cells following treatment with BAY-1895344 (500 nM, 24 h).h, Immunoblot analysis of ETAA1 protein levels in RPE1 p53^−/−^ cells treated with BAY-1895344 (1 μM, 3 h) in the presence or absence of the proteasome inhibitor MG132 (10 μM). i, ETAA1 is recurrently gained or amplified and is rarely subject to homozygous deletion across TCGA tumors. Left, ETAA1 copy-number status (GISTIC) across 14 TCGA PanCancer Atlas cohorts (n = 6,432 tumors), ranked by frequency of gain or amplification. Tumors with copy-number gain (+1) or amplification (+2) are plotted to the right of zero, whereas tumors harboring homozygous deep deletions (−2) are plotted to the left. Deep deletion frequencies were ≤0.3% in all cohorts and were absent in high-grade serous ovarian cancer (TCGA-OV). Right, mean ETAA1 expression levels (protein-coding transcripts per million, TPM) across cohorts. The pan-cancer frequency of ETAA1 deep deletion was 0.06% (4/6,432 tumors). Copy-number and expression data were obtained from TCGA PanCancer Atlas datasets through cBioPortal.

## Materials and Methods

### Cell lines

All cell lines were maintained at 37°C in a 5% CO2 atmosphere with 100% humidity. RPE-1 cells were maintained in DMEM-F12 medium (Invitrogen, USA) containing 10% FBS and 1% penicillin/streptomycin. OVCAR8 and TYKNU cells were maintained in DMEM-high glucose, pyruvate or RPMI-1640, 10% FBS, 2 mM L-Glutamine, respectively, containing 10% FBS and 1% penicillin/streptomycin. HCT116 wild-type, ETAA1-ΔAAD, and ETAA1-ΔAAD-TOPBP1-AID-degron cells, kindly provided by Dr. Cortez’s laboratory (Vanderbilt University, TN, USA)^15,21^, were cultured in McCoy’s medium (Life Technologies, USA) supplemented with 10% DMEM (Life Technologies, USA), 10% fetal bovine serum (FBS) (Life Technologies, USA), and 1% penicillin/streptomycin (Life Technologies, USA). 293T cells were cultured in DMEM (Life Technologies, USA) supplemented with 10% FBS and 1% penicillin/streptomycin (Life Technologies, USA). SF188 and isogenic SF188-H3.3WT, SF188-H3.3K27M cells were cultured as adherent cells in DMEM supplemented with 10% FBS and penicillin-streptomycin (1X).

### Chemicals

The chemicals utilized in this study were Elimusertib (BAY-1895344) (#S9864), Alnodesertib (ART0380) (#E1989), Berzosertib (VE-822) (#S7102), Tuvusertib (M1774) (#E1411), AZD2858 (S7253), XL413 Hydrochloride/CDC7i (BMS-863233) (#S7547), Hydroxyurea (#S1896), ATMi (AZD0156) (Cat. No. HY-100016), DNAPKi (NU-7741) (#S2638), CHK1i (MK-8776) (#S2735) all obtained from Selleck (Houston, TX, USA); and Indole-3-acetic acid (IAA) (#F7425) from Sigma-Aldrich (St. Louis, MO, USA).

### Loss of function CRISPR screen

To generate cell lines stably expressing Cas9-GFP, cells were infected with the Cas9 expression vector pXPR_BRD111 and selected with 10 μg/mL blasticidin for 4-7 days. Cas9-expressing cells were maintained in 2-5 *μ*g/mL blasticidin. Firstly, to determine the IC50 doses for Bay1895344 ATRi, OVCAR8- and TYKNU-Cas9 expressing cells were propagated at different concentrations of the drugs. Lower than IC50 doses (80nM and 125 nM respectively) were used to perform the CRISPR screen to identify factors for ATRi sensitivity. CRISPR screen was performed using the Brunello library in duplicates for each cell line. Pre-determined MOI was used to infect the cells. After transduction of the library and selection for 7-10 days with puromycin the cells were treated with DMSO or ATRi for 14 days with medium/drug change every three days. DNA from DMSO and ATRi-resistant clones were extracted with QIAGEN DNeasy Blood and tissue kits. Cells transduced with the CRISPR library but did not go through ATRi selections were sequenced as input control. Screen was performed in duplicates for each cell line.

### CRISPR Screen data analysis

sgRNA sequences were quantified using next-generation sequencing (NGS) as previously described ^55^. Briefly, PCR was first performed on genomic DNA (gDNA) to attach Illumina sequencing adapters and sample barcodes. Samples were then sequenced on an Illumina HiSeq 2000. Gene scoring was performed as follows. First, PoolQ (version 3.2.9) was used to map the raw sgRNA sequencing reads against the reference library consisting of all Brunello sgRNA sequences and to derive the raw read counts for the sgRNAs. Next, the raw sgRNA read counts were normalized to the total library size as counts per millions (CMPs) and log_2_-transformed with the addition of one. Then, the log_2_-fold change (LFC) for each sgRNA between the drug treated experimental sample and DMSO-treated control sample was computed by taking the difference between their log_2_-CMP values. Finally, the hypergeometric distribution method (https://github.com/mhegde/volcano_plots) was performed on LFCs of the sgRNAs to derive the gene-level LFC estimates and *p*-values.

### Analysis of mRNA expression of TCGA tumors

The mRNA expression of tumors from the Cancer Genome Atlas (TCGA) were obtained from two independent sources. For the analysis of mRNA expression of tumor vs matched normal tissues, the raw HTSeq mRNA expression counts of all TCGA samples were downloaded from NCI Genomic Data Commons Data Portal (https://portal.gdc.cancer.gov/) using a custom Python script. The raw counts were normalized as counts per millions (CPMs) with TMM (weighted trimmed mean of M-values) and log_2_ transformed using the edgeR package ^56^. Tumor and matched normal tissues were identified with sample type code of 1, and 11, respective. The ggpubr R package was used to perform the Wilcoxon rank sum test to show the difference in ETAA1 mRNA expression levels (log_2_-CPMs) between the tumor and the matched normal tissue groups for each cancer type. The test results and the log_2_-CPMs data were plotted using the ggplot2 package in R.

### Cytotoxicity assessment by CellTiter-Glo® Assay

Cells were seeded in 96-well plates at 500 cells per well in 100 μL of complete growth medium and allowed to adhere for 12hrs. Corresponding drugs were diluted in complete growth medium and added to cells at the indicated concentrations (final volume of 200 uL per well after drug addition). After 72 h of treatment, the media was discarded and replaced with 100 uL of fresh media. Then 50 μL of CellTiter-Glo® reagent (Promega, USA) was added to each well according to the manufacturer’s instructions. Luminescence was measured using the CLARIOstar® *Plus* multi-mode plate reader (BMG LABTECH, USA). Data was normalized to DMSO control.

### Clonogenic Assay

A total of 1,000 cells per well were seeded in triplicate in 6-well plates in 2 mL of complete growth medium. After 12 hrs., ATR inhibitors (Bayer and Artios) were diluted in complete growth medium and added at the indicated concentrations (final volume of 4 mL per well). Cells were incubated for 5 to 7 days. Colonies were then washed once with 2.5 mL of 1xPBS, fixed with fixation buffer (10% methanol, 10% acetic acid) for 5 minutes, stained with 2.5% crystal violet (dissolved in 10% ethanol) for 5 minutes, washed till the background is clear, dried overnight, and counted.

### *ETAA1^-/-^* cell generation

For CRISPR/Cas9-mediated knockout of ETAA1, 3 • 10^5^ cells were seeded per well in 6-well plates 24h prior to transfection. Synthetic sgRNAs targeting ETAA1 (5’-GTTACTTTTACTGCACAGGG-3’, targeting exon #1 of ETAA1, Thermo fisherCat # A35533) were complexed with TrueCut Cas9 Protein *v2* (Thermo-Fisher Scientific) in Opti-MEM medium. In parallel, Lipofectamine CRISPRMAX Cas9 Transfection Reagent and Cas9 Plus Reagent (Invitrogen) were diluted in Opti-MEM according to the manufacturer’s protocol. The sgRNA/Cas9 ribonucleoprotein complexes were combined with the lipid mixture and incubated for 10–15 min at room temperature prior to dropwise addition to cells. Cells were passaged 24hrs post-transfection and harvested after an additional 72hrs to assess polyclonal ETAA1 depletion by immunoblotting. Polyclonal knockout populations demonstrating efficient ETAA1 depletion were single-cell sorted into 96-well plates for clonal isolation and downstream validation with immunoblotting against ETAA1.

### Transfection

siRNA transfection: Cells were seeded onto 10-cm plates at a density of 1 × 10^6^ mixed with 20 nM siRNA and Lipofectamine RNAiMAX (13778150, Invitrogen) using the manufacturer’s protocol. The medium was changed 16 hours after the transfection. After 48 hours of transfection, cells were harvested for protein extraction.

ETAA1 siRNA: UGACAAAGCAGUUAGGUAAdtdt

ATR siRNA:AACGAGACUUCUGCGAUUGCUUUU

RAD9a siRNA: J003295-11 (Dharmacon)

ATM siRNA: HSS181473 (Invitrogen)

DNAKPK siRNA: J-005030-06 (Dharmacon)

SMARCAL1siRNA: L-013058-00-0010 (Dharmacon)

ZRANB3siRNA: L-010025-01-0005 (Dharmacon)

PRIMPOLsiRNA: J-016804-17-0005 (Dharmacon)

### Plasmid overexpression

293T wild-type cells were seeded onto 15-cm plates at a density of 5.0 × 10^6^ cells per plate in DMEM medium (Life Technologies, USA) supplemented with 10% fetal bovine serum (FBS) and 1% penicillin/streptomycin. Transient transfections were conducted using Lipofectamine 2000 (Invitrogen, USA). For each 15-cm plate, the transfection mixture consisted of 200 µl Opti-MEM Reduced Serum Medium (Life Technologies, USA), 40 µl Lipofectamine, 20 µg for the GFP-FLAG-ETAA1 plasmid (ref), 15 µg DNA for the FLAG-ATR ^WT^ plasmids (ref) or mutants-ATR ^ll1053R,1096R^ or ATR ^Y1462A,K1463A^ and 5 µg DNA for the HA-ATRIP plasmid (ref). Cells were incubated with the transfection mixture for 72 hours prior to replacing the Opti-MEM with growth medium and treating with the ATR inhibitor. All ATR plasmids mutations were done by Genscript mutagenesis platform and validated by sequencing.

### Cell fractionation

Cell membranes were lysed using a Hypotonic buffer (10 mM Tris-HCl pH 7.5, 1.5 mM MgCl_2_, and 10 mM KCl). The resulting cell lysates were incubated at 4 °C for 5 minutes and then centrifuged at 800 x g for 10 minutes at 4 °C to separate the Cytoplasmic Extract (CE). For nuclear extraction, a mixture of High Salt buffer (20 mM Tris-HCl pH 7.5, 25% glycerol, 1.5 mM MgCl2, 0.2 mM EDTA, and 900 mM NaCl) and Sucrose buffer (20 mM Tris-HCl pH 7.5, 15 mM KCl, 60 mM NaCl, and 0.34 M sucrose) was combined to achieve a final NaCl concentration of 150 mM. Sucrose buffer was added first at the calculated volume, followed by the gradual addition of high salt buffer under constant agitation with a vortex at low speed. Samples were then incubated for 1 hour on a roller at 4 °C. After this time, samples were centrifuged at 800 x g for 10 minutes at 4 °C to separate the Soluble Nuclear Extract ^23^. To isolate the Chromatin fraction (CM), the MNase digestion protocol was followed: The pellet was resuspended in Modified NTEN buffer (50 mM Tris-HCl pH 7.5, 5 mM MgCl2, 300 mM NaCl, 0.5% NP40, 3% glycerol, and 1mM EDTA). CaCl2 was added to the mixture to a final concentration of 1 mM. Nuclei were incubated for 1 minute at 37°C. Then, 2.5 Units per mL of MNase (NEB, USA) were added. Samples were incubated for 1 hour on a roller at 4°C. Digestion was stopped by transferring the extract onto ice and adding EGTA to a final concentration of 5 mM to chelate the calcium. The Chromatin fraction (CM) was clarified by centrifuging the samples at 14,000 rpm for 10 minutes at 4°C. Samples were half diluted with TGN buffer (50 mM Tris-HCl pH 7.5, and 10% glycerol). COmplete EDTA-free protease inhibitor cocktail (Sigma-Aldrich, USA), and PhosSTOP phosphatase inhibitor cocktail (Sigma-Aldrich, USA) were added to all buffers listed.

### Immunoprecipitation (IP)

Samples were incubated with washed Flag-beads (Sigma-Aldrich, USA) for 12 to 16 hours. Beads were then washed five times with wash buffer containing Modified NTEN (50 mM Tris-HCl pH 7.5, 10% glycerol, and 50% NTEN buffer) for 10 minutes on a roller at 4°C. Beads were collected by centrifugation at 3,000 rpm for 3 minutes. The resulting pellet was resuspended in 100 µL of wash buffer, and Flag-peptide (Fisher Scientific, USA) was added to a final concentration of 0.2 µg/µL. Samples were incubated for 1 hour on a roller at 4°C. Following incubation, samples were centrifuged at 14,000 rpm for 5 minutes to collect the supernatant. 4X SDS Dye was added to achieve a final concentration of 1X, and samples were heated at 95°C for 5 minutes. Eluates were resolved by SDS-PAGE. All antibodies used for immunoprecipitation studies are listed in the Antibodies section in Materials and Methods.

### Western blot

Tissues and cells were lysed with NTEN buffer (50 mM Tris-HCl, pH 7.5; 300 mM NaCl; 0.5% NP-40; 3% glycerol; EDTA, 1 mM) supplemented with protease and phosphatase inhibitors for 30 min at 4°C. Lysates were centrifuged at 14,000 rpm for 15 min at 4°C. Protein concentrations were quantified with the BCA protein assay. Proteins were separated by SDS-PAGE, transferred onto a nitrocellulose membrane, and then blocked with 5% BSA or 5% non-fat dry milk in 1X TBST (Tris-buffered saline with 0.1% Tween-20) for 1 hr at room temperature. Membranes were incubated with the appropriate primary antibodies at the dilution recommended by the manufacturer overnight at 4°C. After three washes with 1X TBST for 10 min each, membranes were incubated with HRP-conjugated anti-rabbit or anti-mouse secondary antibodies (1:3000 dilution for each) for 1hr at room temperature. After three additional washes with 1X TBST, protein bands were visualized using Amersham^TM^ ECL Western Blotting Detection Reagent (Cytiva, USA) according to the manufacturer’s instructions.

### Antibodies

Antibodies were sourced as follows: Cell Signaling Technology (Danvers, MA, USA): ATR (#2790S), ATRIP (#2737S), ETAA1 (#77021S), pChk1 (Ser345) (#2348S), pChk1 (Ser317) (#12302S), Chk1 mAb (#2360S), Histone H3 (#9715S), Rad9A mAb (#14484T), gamma H2A.X (pSer139) (#ab81299), PRIMPOL (#34418S); Santa Cruz Biotechnology (Dallas, TX, USA): ATR (C-1) (#sc-515173), TOPBP1 (#sc-271043), beta-Actin (C4) (#sc-47778), Vinculin (H-10) (#sc-25336), RAD9 (#sc-74464), Tubulin (B-7) (#sc-5286); GeneTex (Irvine, CA, USA): pATR (phospho Thr1989) (#GTX128145); Abcam (Waltham, MA, USA): ETAA1 (#ab122245), pRPA32/RPA2 (Ser33) (#ab211877), RPA32/RPA2 mAb (#ab2175), RPA1 (RPA70) mAb (#ab79398), SMARCAL1 (#ab259972),; Life Technologies (Carlsbad, CA, USA): TOPBP1 (#A300111A); Sigma-Aldrich (St. Louis, MO, USA): Anti-Flag produced in rabbit (#F7425), pRPA32 (S4/S8) (#PLA0071); Fortis Life Sciences (Boston, MA, USA): pKAP-1 (#S824), KAP-1 pAb (#A300-274A); ATM (sc-377293), DNAPK (#4602S), Proteintech: ZRANB3 (#23111-1-AP),,

All antibodies were diluted as recommended by the manufacturer and used for Western blotting. Secondary antibodies, anti-rabbit IgG (#sc-2357) and anti-mouse IgG (#A16011) conjugated with horseradish peroxidase, were obtained from Santa Cruz Biotechnology (Dallas, TX, USA) and from Life Technologies (Carlsbad, CA, USA), respectively. All antibodies were diluted as recommended by the manufacturer and used for Western blotting.

### Cell cycle FACS analysis

To determine cell cycle profiles, actively growing cells (60–70% confluency) were treated with ATR inhibitor (500 nM, 3hrs) and pulsed with 20 µM EdU for 15 min prior to collection. Cells were then processed using the Click-iT Plus EdU Flow Cytometry Assay Kit (Thermo Fisher Scientific) according to the manufacturer’s instructions. DNA was stained after click reaction with FxCycle Violet (Thermo Fisher Scientific). Samples were analyzed by flow cytometry using a CytoFLEX S instrument, and data were analyzed using FlowJo software.

### Immunofluorescence analysis

Cells were cultured on coverslips (Fisherbrand) overnight and treated as indicated in figure legends. To capture chromatin-bound proteins cells were directly pre-extracted with CSK buffer (10 mM PIPES pH 6.8, 100 mM NaCl, 1 mM MgCl_2_, 1 mM EGTA and 0.5% Triton X-100) for 4 min on ice and then fixed in 4% paraformaldehyde (PFA; Sigma) in PBS for 15 min at room temperature (RT). Cells were subsequently permeabilized and blocked for 1 h at RT using a blocking buffer containing 0.5% Triton X-100 (Sigma), 10% FBS (Thermo-Fisher), 1% BSA in PBS. After permeabilization and blocking, cells were incubated in antibody dilution buffer (same as blocking buffer with 0.3% Triton X-100) with primary antibodies overnight at 4°C in a moist chamber and subsequently after PBST washing the corresponding secondary antibodies for 1 h at RT. Cells were then washed in PBST (0.05% Tween 20) and mounted using mounting media with DAPI (Vector Laboratories).

### Proximity ligation assay

To detect TOPBP1-ATR association, PLA reactions were performed with the indicated antibodies according to the manufacturer’s instructions (Sigma-Aldrich, DUO92101). Cells were plated in fresh media overnight, and next day EdU was added for 15 minutes at 20 uM before cells were processed for PLA. Cells were pre-extracted in 1X PBS containing 0.5% NP-40 for 5 minutes on ice, fixed with 4% paraformaldehyde for 15 minutes, and finally re-permeabilized in 1X PBS containing 0.5% Triton-X100 for 10 minutes. Next, the EdU Click-iT chemistry reaction was performed as described (Invitrogen) with an AlexaFluor 488-picolyl azide probe. Cells were washed and blocked in blocking buffer of 10% FBS in PBS for 1 hr. Cells were incubated overnight at 4°C with primary antibodies diluted (1:100 for each antibody) in antibody diluent. The next day, cells were washed with PLA wash buffer A and incubated with anti-mouse and anti-rabbit probes for 1 hour at 37°C. Unhybridized probes were washed off. This was followed by ligation for 30 minutes at 37°C, washing, and amplification for 1.5 hours at 37°C with PLA Amplification Red. Next, the cells were mounted in anti-fade mounting media with DAPI. Cells were imaged on a Zeiss microscope at 63X magnification, with Texas Red corresponding to PLA signal, DAPI for DNA stain, and 488nm for incorporated EdU. ImageJ was used to quantify PLA dots in nuclei and to identify/isolate the S phase cells.

### AlphaFold3 (AF3) structure prediction

Amino acid sequences for human ATR (UniProt accession Q13535), ETAA1 (Q9NY74), TOPBP1 (Q92547) were retrieved from UniProtKB and used for AF3 prediction with default settings. Initial binary interaction analyses were performed using full-length ATR with either ETAA1 or TOPBP1 to identify potential interaction interface. After defining the likely interaction regions, AF3 predictions(https://alphafoldserver.com/) were carried out using two molecules of ATR (aa 908-2644), consistent with ATR dimerization, together with and two molecules of either ETAA1_AAD (aa 99-146) or TOPBP1_AAD (aa 1136-1165), as well as two ATP molecules and two Mg^2+^ ions. To remain within the token limit allowed for each prediction job, truncated protein constructs encompassing only the regions involved in the complex formation were used. We note that our AF3 models of ATR(ΔN907) with TOPBP1 or ETAA1 did not include ATR inhibitors, and that AF3 is not well suited to predicting long-range allosteric effects. Because of AF3 token limits for the dimeric ATR–ATRIP–activator complexes, we modeled ATR lacking its first 907 residues, based on full-length predictions that identified no interfaces in this region. Only the top model from each run was selected for further analysis. Structural analyses of AF3-predicted models and structure figure generation were performed using UCSF ChimeraX.

### Kinase assay

FLAG–ATR–HA–ATRIP complexes were expressed in HEK293T cells for 72 hours. Cells were washed with phosphate-buffered saline and incubated in hypotonic buffer (20 mM HEPES, pH 7.9, 1.5 mM MgCl_₂_, 10 mM KCl, 0.2 mM PMSF, and 0.5 mM DTT) on ice to induce swelling, followed by lysis via Dounce homogenization and centrifugation to isolate nuclei. Nuclear proteins were extracted using high-salt buffer (20 mM HEPES, pH 7.9, 25% glycerol, 1.5 mM MgCl₂, 350 mM NaCl, 0.5 mM DTT, 1 mM NaF, 1 mM sodium orthovanadate, 10 mM β-glycerophosphate, and protease inhibitors), incubated on ice, and clarified by centrifugation. Extracts were diluted with no-salt buffer (20 mM HEPES, pH 7.9, 20% glycerol, 0.1% Tween 20, and 0.2 mM PMSF) and re-clarified to obtain nuclear extracts. Following preclearing with Protein A/G agarose beads, HA-tagged complexes were immunoprecipitated using HA-conjugated beads at 4°C with rotation for 3 hours. Beads were washed with TGN lysis buffer (50 mM Tris, pH 7.5, 150 mM NaCl, 10% glycerol, 1% Tween 20, 0.5 mM DTT, 1 mM NaF, 1 mM sodium orthovanadate, 10 mM β-glycerophosphate, and protease inhibitors), followed by a lithium chloride wash and kinase buffer washes. Kinase buffer (1×) was prepared from a 2x stock (20 mM HEPES, pH 7.5, 100 mM NaCl, 20 mM MgCl_₂_, 20 mM MnCl_₂_, 2 mM DTT, and 10 mM β-glycerophosphate). Beads were resuspended in kinase buffer and maintained on ice for downstream kinase assays. Kinase reactions were assembled with purified ∼16 nM ATR–ATRIP complex, 5 pmol GST-AAD, 0.95 uM GST-MCM2 (79–138) substrate, 10 uM ATP, and 27.8 nM [γ-³²P] ATP, incubated at 30°C for 20 minutes, and terminated by addition of 2x SDS sample buffer. Reaction products were resolved by SDS–PAGE and analyzed by Coomassie staining or immunoblotting, and substrate phosphorylation was detected by autoradiography.

### RNA isolation, cDNA preparation and qRT PCR

Total RNA was extracted from cells using RNeasy mini kit (QIAGEN) using the manufacturer’s protocol. 1 μg of total RNA was used to generate cDNA using SuperScript III First-strand synthesis system (Invitrogen). qPCR was done using the 2X SybrGreen Mastermix (Applied Biosystems). Primers used:

ETAA1 expression primer 1: Hs.PT.58.39180024 (IDT)

Forward: GTTGCCCTACTCATCCCTTTG; Reverse: CTGTCATCATCTTTCCTTCGC

ETAA1 exp primer 2: Hs.PT.58.40625133 (IDT)

Forward: CATATTGTTAATCGTATTGCTCCTCA; Reverse: TGTTTTTAACTTTGTGCAGCTGA

HPRT1 primer:

Forward-TGCTCGAGATGTGATGAAGG; Reverse: AATCCAGCAGGTCAGCAAAG

### DNA fiber assay

DNA fiber assays were performed to measure replication fork speed. Exponentially growing cells were sequentially pulse-labeled with the thymidine analogs CldU and IdU. For fork speed assays, cells were labeled with 100 μM CldU for 30 min, washed three times with PBS, and then labeled with 100 μM IdU for 45 min, both labeling were done with ATRi treatment concomitantly (BAY1895344, 500nM) or tuvusertib (100nM).

After labeling, cells were harvested by washing three times with cold PBS, pelleted at approximately 1100 × g for 5 min at 4°C, and resuspended in 50 μl PBS. The cell suspension was mixed with an equal volume of UltraPure low-melting-point agarose and transferred into plug molds. Agarose plugs were allowed to solidify at 4°C for 1 h and then incubated in lysis buffer containing 0.5 M EDTA, 10% N-lauroylsarcosine sodium salt, and Proteinase K at 50°C for 16–18 h. Following lysis, agarose plugs containing the DNA fibers were washed extensively with TE buffer. The agarose was then melted at 68°C and the plug treated with β-Agarase to digest the agarose, releasing the DNA fibers into solution. Silanized coverslips were then immersed into the DNA solution and withdrawn at a constant low speed using a DNA fiber combing apparatus (Genomic vision). Combed coverslips were dried/dehydrated at 65°C for an hour. Combed coverslips were then denatured/dehydrated using 0.5M NaOH + 1M NaCl for 8 min followed by sequential fixation in 70%, 90% and 100% ethanol respectively.

For immunodetection of incorporated thymidine analogs, CldU and IdU tracts were detected using rat anti-BrdU (ABCAM 6326, 1:50) and mouse anti-BrdU (BD Biosciences 347580, 1:6.25) primary antibodies, respectively, diluted in Block Aid solution and incubated overnight at 4°C. Coverslips were washed three times each with PBS containing 0.1% Tween-20 and incubated with Alexa Fluor–conjugated anti-rat (ABCAM 6565, 1:12.5) and anti-mouse (AB97035, 1:12.5) secondary antibodies for 45 min at room temperature. The single stranded DNA was simultaneously labeled with a mouse anti-ssDNA antibody (DSHB, 1:6.25) for 90 minutes and secondary with Goat anti-mouse antibody (BD 564877, 1:6.25) for 45 mins. After three additional washes with PBS–0.1% Tween-20, and a fourth wash with PBS, the coverslips were fixed again sequentially in 70%, 90% and 100% ethanol respectively. Immunostained coverslips were then mounted onto positively charged slides with superglue. Fibers were scanned using the FiberVision system and analyzed in ImageJ. CldU and/or IdU track lengths were quantified, and results were graphed using Prism software 10 (GraphPad).

### ssDNA Gap assay

For experiments with the ssDNA-specific endonuclease S1, cells were similarly labeled by sequential incorporation of CIdU and ldU (according to the labeling schema presented in figures). After the ldU pulse, cells were treated with CSK100 buffer (100 mM NaCl, 10 mM MOPS, 3 mM MgCl2, 300 mM Sucrose, 0.5% Triton X-100 in water, adjusted to pH 7) for 10 min at room temperature, then incubated with S1 nuclease buffer (30 mM sodium acetate, 10mM zinc acetate, 5% (v/v) glycerol, 50mM NaCl in water, adjusted to pH 4.6) with or without 20 U/mL S1 nuclease (Invitrogen, 18001-016) for 30 min at 37 °C. The cells were then scraped in PBS + 0.1% BSA and centrifuged at 5200xg for 5 min at 4 °C. Cell pellets were resuspended at 1,500 cells/mL, spotted 2.5μL on positively charged microscope slides, and lysed with 7.5μL spreading buffer for 8 min at room temperature. Individual DNA fibers were released and spread manually by tilting the slides at 45 degrees. After air-drying, fibers were fixed by 3:1 methanol/acetic acid at room temperature for 3 min. After air-drying again, fibers were rehydrated in PBS, denatured with 2.5 M HCl for 30 min, washed with PBS, and blocked with blocking buffer (PBS + 0.1% Triton X-100 + 3% BSA) for 1 h. Next, slides were incubated for 2.5 h with primary antibodies (IdU, Becton Dickinson 347580 1:100; CldU, Abcam 6326 1:100) diluted in blocking buffer, washed several times in PBS, and then incubated with secondary antibodies (IdU, donkey anti-mouse, A32766 Alexa Fluor 488 1:200; CldU, donkey anti-rat, A48272 Alexa Fluor 647 1:200) in blocking buffer for 1 h. After washing and air-drying, slides were mounted with Prolong (Invitrogen P36930). Finally, green and red signals (measure 50-100 fibers for each experiment by Fiji software) were visualized by fluorescence microscopy (Axioplan 2 imaging, Zeiss) for the active replication at the single-molecule level.

Silanized coverslips were in-house prepared before the DNA fiber assays. Glass coverslips were placed in Wash-N-Dry racks and immersed in 100% ethanol for 10 min and then left to airdry under the fume hood for 30 min. Both sides of the coverslip were then treated using a UV ozone cleaner, 30 min on each side. Coverslips were then dehydrated in the rack for 1h in a hybridization oven set to 70°C. For silanization, coverslip racks were submerged overnight in a glass desiccator jar containing 70 ml N-heptane (Millipore Sigma, Cat# 142-82-5) and 1 ml silane (Octenyltrichlorosilane Cat# 539279 Sigma Aldrich), with Drierite present to maintain a dry environment. The following day, after overnight silane treatment, the coverslip racks were washed with distilled water for 5 min and then left to airdry in the fume hood. The coverslips were then submerged in fresh chloroform for 5 min and then left to airdry. Coverslips are stored in room temperature away from light and made fresh for each assay use.

### Electron Microscopy analysis

Replication fork architecture was analyzed using the standard protocol ^57^. Briefly, asynchronous population of cultured cells was treated with 500nM ATRi for 3 hours. Cells were harvested and fork architecture was *in vivo* cross-linked by 10 µg/ml of 4,5′,8-trimethylpsoralen and pulse irradiation with 365 nm monochromatic UV light (BLX312 UV cross linker, Vilber Lourmat). DNA was extracted from the cross-linked cells with lysis buffer (1.28 M sucrose, 40 mM Tris–HCl [pH 7.5], 20 mM MgCl_2_, and 4% Triton X-100) and digested in digestion buffer (800 mM guanidine–HCl, 30 mM Tris–HCl [pH 8.0], 30 mM EDTA [pH 8.0], 5% Tween-20, and 0.5% Triton X-100) in the presence of 1 mg/ml Proteinase K at 50°C for 2 hours. DNA was then separated by phase separation using chloroform: isoamyl alcohol (24:1) and precipitated with 0.7 volume of isopropanol. DNA was then washed with 70% ethanol before drying and resuspending in TE buffer. 12 µg of the genomic DNA was then digested with PvuII-HF (New England Biolabs) restriction enzyme. Digested genomic DNA fragments were concentrated using Microcon centrifugal columns (Merck) according to the manufacturer’s instructions. The benzyldimethylalkylammonium chloride (BAC) method was used to spread the DNA on the water surface and then loaded onto carbon-coated nickel grids. Finally, DNA was coated with 8 nm thick platinum using a high-vacuum sputter EM ACE600 (Leica Microsystems). High-throughput, automated imaging was performed with a transmission electron microscope (FEI TALOS) setup with a BM-Ceta camera and MAPS 3.18 software. Annotated forks were stitched using the ForkStitcher tool (https://github.com/jluethi/ForkStitcher) and at least 70 replication fork intermediates were quantified per experiment. Fiji software was used to process the images and analyze the ssDNA gaps^58^.

### *In vivo* xenograft study

All animal experiments were approved by the Dana-Farber Institutional Animal Care and Use Committee (IACUC) and conducted in accordance with NIH guidelines for animal welfare. Mice were housed under standard conditions with ad libitum access to food and water. Female NSG mice (NOD.Cg-Prkdc^scid^ Il2rg^tm1Wjl^/SzJ; Taconic Laboratories), aged 6–8 weeks, were used for all experiments. A total of 2 × 10LJ cells were injected subcutaneously into the flank. Tumors were allowed to grow to approximately 100 mm³, after which mice were randomized into treatment groups.Mice were treated with elimusertib at the maximum tolerated dose (MTD; 37 mg/kg) or vehicle control (10% ethanol, 60% PEG400, 30% sterile water) via oral gavage. Treatment was administered twice daily for three consecutive days followed by four days off treatment. Treatment initiation occurred 10–12 days post-injection, once tumors reached the target volume (∼100 mm³). Tumor growth was monitored weekly. Tumor volume was calculated using the formula: (length × width²)/2. Animal health was assessed daily, including monitoring for signs of distress and weight loss. Mice were euthanized if tumor volume exceeded 2000 mm³ or if body weight loss reached 15%. % inhibition calculated as follows:

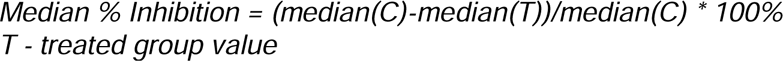

For pharmacodynamic analyses, tumors from randomly selected mice in both vehicle and elimusertib-treated groups were collected, formalin-fixed, paraffin-embedded, and sectioned. Immunohistochemical staining and quantitative analysis were performed using HALO image analysis software (Indica Labs), with services provided by iHisto (https://www.ihisto.io/).

Data are presented as mean ± standard error of the mean (SEM) unless otherwise indicated. Tumor growth curves were analyzed using two-way repeated-measures ANOVA with appropriate post hoc multiple comparison tests. End-point tumor volumes and immunohistochemical quantifications were compared using unpaired two-tailed Student’s *t*-tests or one-way ANOVA, as appropriate. Randomization was used to assign animals to treatment groups, and investigators were blinded. Statistical analyses were performed using GraphPad Prism software, and a *p* value < 0.05 was considered statistically significant.

### Endometrial Patient derived organoid (PDO) generation and 3D cell viability assay

Tumor samples from patients with high-grade endometrial cancer (EC), including biopsies and surgical resections, were collected under protocol 02-051. These samples were dissociated and cultured as 3D patient-derived organoids (PDOs) in Cultrex BME (R&D systems). PDOs were seeded in 5uL domes in 96-well plates (Corning) and treated with escalating concentrations of tuvusertib (Selleckchem). After 6 days, viability was assessed by CellTiter-Glo 3D Cell Viability Assay (Promega). IC_₅₀_ values were calculated by nonlinear regression (log[inhibitor] vs. normalized response, variable slope) in GraphPad Prism.

